# Body-to-brain signaling architecture revealed by X-ray-based trigeminal projectome reconstruction

**DOI:** 10.64898/2026.11.27.769754

**Authors:** Ben Gerhardt, Matias Mugnaini, Pius Ladenburger, Jette Alfken, Paul Meyer, William Chevremont, Peter Cloetens, Marina Eckermann, Tim Salditt, Michael Brecht

**Affiliations:** Bernstein Center for Computational Neuroscience, Humboldt-Universität zu Berlin, Germany; Max Planck School of Cognition, Leipzig, Germany; Charité – Universitätsmedizin Berlin, Einstein Center for Neurosciences, Berlin, Germany; Institut für Röntgenphysik, Georg-August-Universität Göttingen, Germany; Max Planck School of Photonics, Jena, Germany; ESRF, The European Synchrotron, Grenoble, France; Biomedical Photonics - IAP, Universität Bern, Bern, Switzerland; Neurocure Cluster for Excellence Berlin, Germany

## Abstract

Understanding the relationships of body and brain requires wire-by-wire tracing of sensory afferents from periphery to brain^1–4^; this challenge is rarely met in mammals because centimeter-long distances are involved. Here, we confronted this by reconstructing the body-to-brain projectome of trigeminal vibrissa innervation through multiscale X-ray imaging at two synchrotron sources. Nerve, ganglion and brainstem showed strict vibrissa-to-vibrissa but not within-vibrissa topography. We observed a highly stereotyped axonal architecture of axon diameters and Ranvier node spacing along the body-to-brain path. Ranvier nodes were closely spaced and estimated conduction velocity was low in the follicular periphery and brain but high in the remaining nerve. The dense spacing of nodes in the follicle is presumably energetically costly and might boost and stabilize mechanically evoked action potentials. Mechanoreceptor types differed in absolute conduction-velocities, indicating a type-specific sequence of sensory relay. Specifically ringwulst innervating club-like types^5–7^ showed a bimodal estimated-velocity profile, linked to follicle and ganglion positioning. In the brainstem, projections formed heterogeneous type-specific maps, such that estimated relay times and terminal follicle-position co-varied rostro-caudally. The vibrissal system is well-known for its remarkable temporal acuity^8–10^ and we suggest that the high degree of anatomical precision in afferent architecture underlies such well-timed signaling.

---

The anatomical organization of sensory afferents provides the structural basis for the transfer of information from the body to the brain. Capturing this sensory *projectome* ^1^ thus is a prerequisite for understanding body-brain relationships. Achieving the comprehensive and detailed description necessary to reveal such organization, however, remains challenging.

For invertebrates and in part for small vertebrates, serial section electron microscopy successfully provided such embodied maps ^2–4^. Mammalian projectomics instead, has so far relied on optical methods ^11,12^, preventing (unless sparsely labelled) single-axon traceability. Thus, dense reconstruction of a mammalian sensory projectome where tightly mingled axons extend through centimeter-long distances requires a strategically different approach.

X-ray imaging provides a solution to this problem by offering isotropic resolution at the intersection of light and electron microscopy ^13–15^ and has already granted dense neuronal reconstructions in millimeter-sized tissues^13,16–18^. Here, we combined the power of two synchrotron sources, that operate at different scales (millimeter and centimeter) with down to nanometer resolution, to reconstruct the ∼1.6 centimeter-long trigeminal afferent ensemble from intact mouse vibrissa-nerve-brainstem samples. By applying automated and manual segmentation methods to our multiscale imaging data, we derived an unprecedented wire-by-wire projectome of trigeminal vibrissa afferents—the connection between the sensory periphery and the brain.

Present in >90% of mammals ^19^, vibrissae (whiskers) offer a highly tractable model system for studying body-brain relations, owing to their precise, topographic organization across the brain in form of brainstem ‘barrelettes’, thalamic ‘barreloids’ and cortical ‘barrels’ ^20–24^. Vibrissae are rooted in follicles, each innervated by a set of ∼100 sensory neurons composed of only few morphologically distinct types ^18,25,26^ with well-characterized structure-function relationships ^5,7,27–30^. The sensory information encoded by these afferents is relayed to the trigeminal brainstem with astonishing temporal acuity ^8–10^ and conveys enough information for direct extraction of complex features such as texture ^9^, self-motion ^29,31^ or object distances ^32–34^. The axonal architecture and projection motifs that underlie these remarkable performances however, remain elusive.

In our end-to-end analysis of vibrissa afferent ensembles we built heavily upon this foundational work and 1) assessed mystacial pad topography across scales and levels of the projectome, 2) analyzed the body-to-brain signaling architecture by estimating conduction properties from axonal geometry and 3) characterized the axons of known mechanoreceptor types based on their estimated conduction and projection profiles. Our results indicate an unexpectedly high degree of anatomical precision that constrains the spatial and the temporal aspects of somatosensory relay from body-to-brain.

## X-ray based reconstruction of an embodied vibrissa-nerve-brainstem projectome

Our strategy for reconstructing a sensory projectome of trigeminal vibrissa innervation (Fig. 1a) was based on multiscale X-ray imaging of intact vibrissa-nerve-brainstem samples. First, we established a sample preparation, which preserves the entire pathway from vibrissa follicle through nerve, ganglion and into the brainstem. We achieved this by optimizing dissection protocols that maintain body-brain connectivity guided by micro-computed tomography imaging (microCT), and refinement of existing centimeter-scale sample staining and resin embedding protocols^35^ for improved compatibility with synchrotron X-ray imaging. This resulted in 2.8 x 25 mm (diameter x length) ‘*vibrissa-nerve-brainstem*’ samples (Extended Data Fig. 1). X-ray phase-contrast tomography (XPCT) of such entire samples at the GINIX setup of the P10 beamline (DESY, Hamburg, Germany) generated ∼3 x 3 x 25 mm volume images at 650 nm isotropic voxel size, which allowed tracing of myelinated axons across the entire dataset in context with surrounding tissue (Fig. 1b). Through cumulative work in multiple synchrotron beam time shifts we were able to image and subsequently reconstruct myelinated axons in three samples, which overall yielded >5 m axonal wiring (Extended Data Fig. 1).

**Fig. 1.**
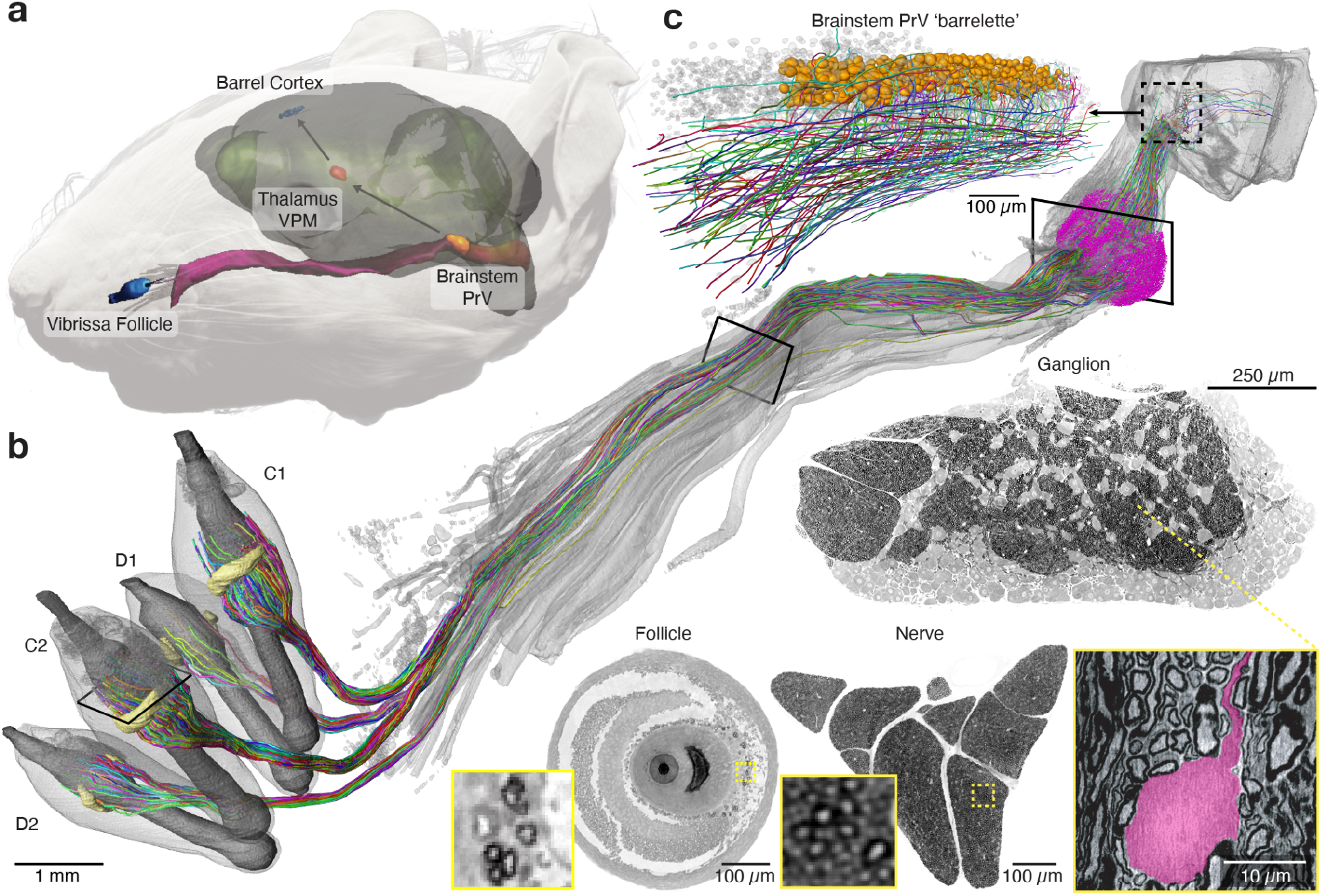
Body-to-brain projectome reconstruction of trigeminal vibrissa innervation from multiscale X-ray data. **a,** The vibrissa follicle (C2 follicle in blue, enlarged) is innervated by mechanosensory afferents that project in parallel to the trigeminal nuclei PrV (orange), SpO, SpI and SpC (transparent yellow). PrV gives rise to the lemniscal pathway via thalamus (ventro-posterior-medial thalamus; VPM) and to the somatosensory ‘barrel’ cortex. **b,** XPCT derived wire-by-wire reconstruction of C1, C2, D1 and D2 vibrissa follicle innervation grants a synopsis of sensory innervation, ganglion soma (magenta) and brain targeting, embedded in peripheral tissue context. Individual axons are displayed in random colors. Virtual slices through follicle, nerve and ganglion are shown at positions corresponding to positions along the trigeminal nerve as indicated by black frames. Insets show individual myelinated axons at higher magnification. **c,** XNH derived PrV reconstruction including nuclei of the tube-like C2 barrelette in orange (shown at double size for improved visibility) and peripherally identified afferents in random colors.

From body-to-brain, afferent innervation projects through heterogenous tissues: i) vibrissa follicles that host complex accessory structures which interact with mechanosensory afferent endings; ii) the trigeminal nerve which is made up from distinct axonal fascicles; iii) the trigeminal ganglion, a ∼3 mm long cluster of cell bodies that parent the afferent axons; and iv) the brainstem where the trigeminal nerve transitions into a tract running parallel to the trigeminal nuclei that it innervates (Fig. 1b). The predominant target of trigeminal afferent projections is the principal trigeminal nucleus (PrV), where individual vibrissae map onto barrelettes - tube-like columns of second order neurons that in turn give rise to the trigemino-thalamic projections (lemniscal) pathway ^36,37^. In the brainstem, the thin fiber diameter of branches (mean = 1.9 µm; std ± 0.31), the large surrounding neuropil volume and the tightly packed trigeminal tract required imaging the barrelette region with higher resolution and improved contrast. Thus, we trimmed down the sample to make it compatible with X-ray holographic nano-tomography imaging (XNH) at the ID16A beamline of the European Synchrotron Facility (ESRF, Grenoble, France), where <100 nm voxel sizes can be achieved ^13^. We identified the relevant target regions in the trigeminal brainstem of the three samples based on axonal reconstruction from XPCT data, and trimmed each sample to a small 1.2 x 1.2 x 5 mm pillar containing the tract and PrV (Extended Data Fig. 1).

Next, we imaged these samples with XNH at 95 nm voxel size (Extended Data Fig. 1), covering 450 x 750 x 950 µm in two dataset and at 100 nm voxel size covering 350 x 420 x 950 µm in one dataset. We identified and matched axons from XPCT datasets to XNH datasets by alignment of overlapping regions (Extended Data Fig. 1). Through a combination of manual annotation and machine learning based segmentation, we were able to reconstruct axonal architecture and nuclei in the XNH brainstem datasets. This allowed identification of barrelettes based on nuclei density in the coronal plane from which the characteristic tube-like layouts emerged (Fig. 1c).

Together, we presented advances in 1. Preparing and staining large-scale samples for synchrotron X-ray imaging and 2. Combining imaging at two synchrotron facilities that operate at different scales in the same sample. This enabled end-to-end reconstruction of centimeter-long trigeminal vibrissa axons with non-neuronal tissue context from body-to-brain. In the remainder of the manuscript we focus on linking vibrissa follicle innervation ^5,6,18,25,26,29,30^ with the ganglion and PrV barrelette inputs.

## Across but not within follicle somatotopic information is preserved along the sensory projectome

Vibrissae of the rodent mystacial pad are represented in the brain following a precise, well-described topography ^20–23^. The facial macro-vibrissae arrangement (i.e. rows A-E and arcs 1-5, Fig. 2a) repeats in the brainstem barrelettes, the thalamic barreloids and the cortical barrels. There is also scattered evidence for whisker topography in the trigeminal ganglion ^38–40^. Moreover, whether afferents streaming from the ganglion maintain that order along the nerve or whether such an order is lost to only emerge at the peripheral and central targets, has not been systematically studied. We leveraged these established aspects of vibrissal somatotopy to test the capacity of our X-ray-based projectome and set out to determine its extent end-to-end.

**Fig. 2.**
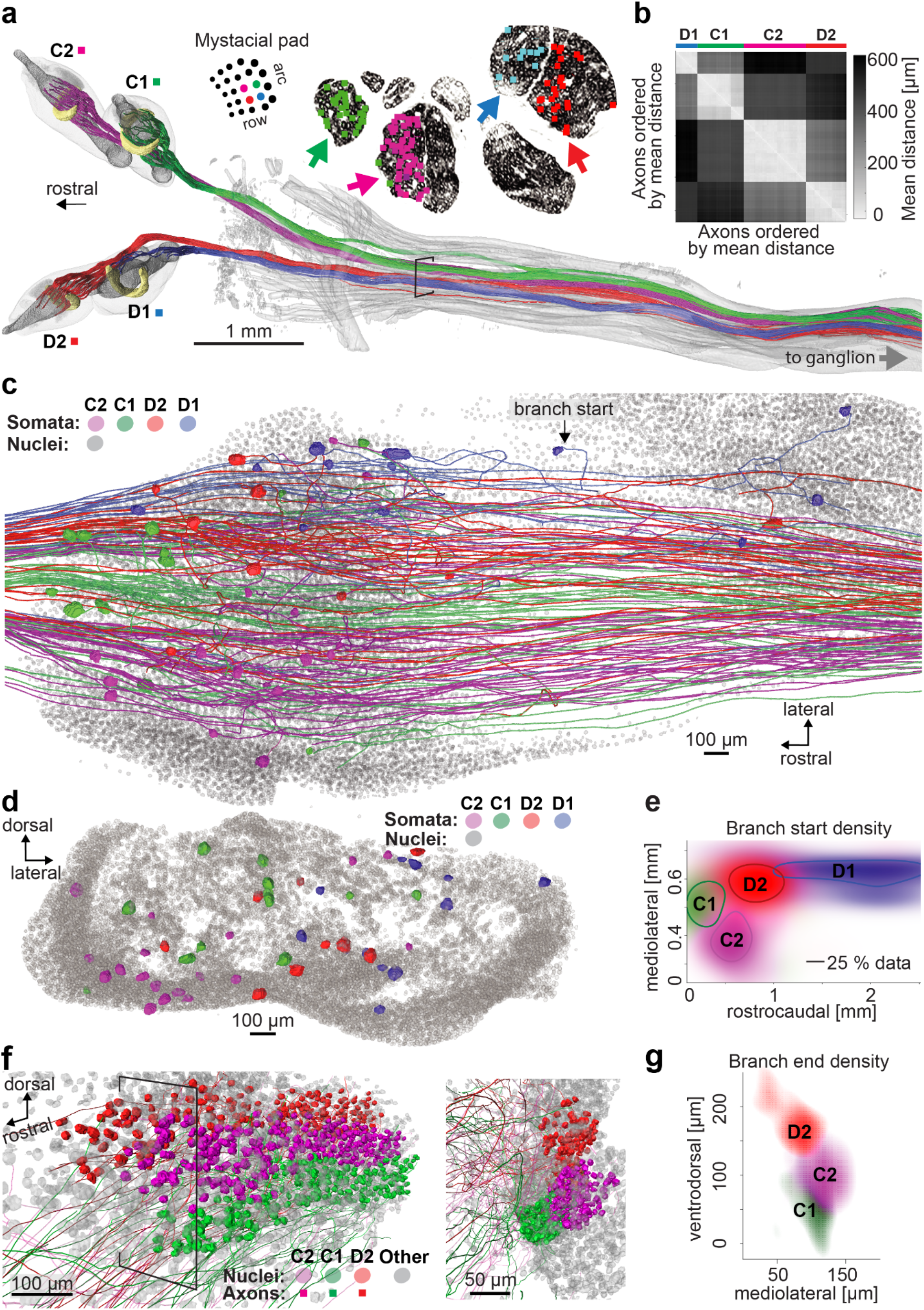
Across follicle topography in the trigeminal nerve, ganglion and brainstem. **a,** Rendering of C2 (magenta), C1 (green), D2 (red) and D1 (blue) whisker follicle afferents showing their largely segregated trajectory along the trigeminal nerve. Cross-sectional inset (black square) and orientation indicated. Center: magnified inset with the axon’s position overlaid to raw data and colorcoded. Colorcoded mystacial pad indicated. **b,** Afferents’ mean pairwise distance along the nerves’ end-to-end rostro-caudal extension. Distance was estimated for each cross-sectional plane perpendicular to the nerves’ rostro-caudal axis. Mean was taken across all planes. Afferents (rows and columns in the matrix) are ordered by their mean distance in the sample. The top colorbar shows the axons’ follicle identity recovered with hierarchical clustering. **c,** Rendering of C2, C1, D2 and D1 somata, axons and branches across ganglion rostro-caudal to medio-lateral plane. **d,** Frontal-view rendering of the ganglion’s C2, C1, D2 and D1 somata overlaid to the nuclei (gray) of the remaining unidentified somata. Somata belongs to the subset of afferents that could be connected to the cell body’ s initial segment (n = 18, 14, 9, 12, respectively). Colorcoded as in **a**. Coordinates indicated. **e,** Density of somata branch start. Colorcoded as in **a**, same plane as **c**. **f,** Side-view rendering of nuclei, axons and branches in the brainstem’s PrV nucleus. A subset of nuclei were assigned to barrelettes following the axons’ branch ending positions. Colorcoded as in **a**. Cross-sectional inset indicated (black square) and shown to the right (i.e. medio-lateral to ventro-dorsal plane). **g,** Density of the axon’s branch ends colorcoded as in **a**, same orientation as the inset in f.

We visualized the full extent of afferents belonging to four vibrissa follicles from the same trigeminal nerve (C2, C1, D2, D1; n = 43, 32, 28, 14) and observed that afferents from neighboring follicles run jointly through the nerve, keeping their relative distance (Fig. 2a). Further, afferents’ mean pairwise Euclidean distance was sufficient to retrieve that order (Fig. 2b). Ganglion architecture was studied using a subset of these afferents (C2, C1, D2, D1; n = 33, 28, 21, 12) where we could reconstruct the myelinated branch that protrudes from the pseudo-unipolar somata and gives rise to their characteristic T-shaped junction. A smaller subset of these branches could be traced through the axons’ unmyelinated initial segment, and connected to their somata (C2, C1, D2, D1; n = 18, 14, 9, 12). We found that somata and branch starts that share a target follicle tend to be clustered (Fig. 2c, 2d). Rows rather than arcs dominated the representation in the mediolateral coordinate (Fig. 2e; Extended Data Fig. 2) ^40^. The opposite was true in the dorsoventral coordinate. Next, we retrieved the brainstem barrelettes by using soma nuclei density and assigning vibrissa follicles to nuclei based on their proximity to afferent branch endings (C2, C1, D2; axons = 31, 19, 21; branch ends = 74, 41, 33; Fig. 2f, 2g). Furthermore, we tested whether projectomic features were sufficient to infer target body organs (vibrissae). We reliably decoded the afferents’ vibrissa follicle identity by using their axon trajectories in the nerve, the branch start positions in the ganglion and branch endings in the brainstem (Extended Data Fig. 3). Dorsoventral features showed a higher performance (accuracy: 83.1 %) than mediolateral (66 %) or their combination (76 %). Remarkably, the 3 individual instances of the trigeminal path showed significant performance (nerve, ganglion and brainstem: 90, 52 and 63 %).

Last, the position of afferent terminals around the vibrissa plays an important role in the encoding of self-motion^29,31^ and passive deflection direction^6^. Therefore, we asked whether this within-follicle order is also preserved in the architecture of the early trigeminal system. We found that the linearization of the optimal angular arrangement of afferents, evident at the follicles’ nerve entrance (Extended Data Fig. 4) ^18^, fades and is absent in most of the nerve trajectory. Interestingly, pairs of afferents located within 60° in the follicle tend to be found closer to each other in the nearly 2 mm-long follicular representation in the ganglion. This partial correspondence between the arrangement of the afferent branch origins in the ganglion and their terminals in the follicle, suggests a weak but significant within-follicle topographical organization. Instead, no significant relationship was found between the afferent terminal angular positions in the follicle and their branch targets in the brainstem.

Overall, our results indicate a greater stability of across-vibrissa compared to within-vibrissa representations. Critically, the ability to reconstruct this well-established somatotopy from projectome features, together with our finding that this organization extends throughout the trigeminal nerve, supports the validity of our X-ray-based projectomic approach.

## A common axonal architecture underlies vibrissa-to-brain signaling

The temporal acuity of trigeminal vibrissa afferents ranks amongst highest in biology ^10^, a property which critically depends on axonal geometry ^41–43^. Our vibrissa-nerve-brainstem reconstruction allowed us to assess axonal geometry end-to-end. We trained a convolutional neuronal network to automatically segment lumen diameter and myelin thickness from traced axon skeletons and also reconstructed Ranvier node positions (Fig. 3a). As expected, axonal conduction properties were highly correlated ^41,44^ (Extended Data Fig. 5). Surprisingly, quantification of axonal properties underlying conduction properties along the entire extent of afferent trajectories (Fig. 3b-3f) revealed highly stereotyped changes from body-to-brain: Ranvier node spacing inside the follicle was short, increased in the peripheral nerve branch, again decreased at ∼60% nerve path-length and dropped further in the brain (Fig. 3c, 3d). Similarly, lumen diameter and myelin thickness were not constant, but marked by stereotypical changes throughout their trajectories (Fig. 3e). After leaving the follicle, both lumen and myelin jointly increased in thickness by ∼10%. At ∼60% nerve path length, myelin thickness increased, while lumen diameter remained constant. Across all axons, lumen diameter steeply increased by ∼20% from the peripheral to the central nerve branch (i.e. at the ganglion branch node) (Fig. 3e, 3f). Upon transitioning from Schwann to oligodendrocyte myelination (i.e. the transition from periphery to brain), both lumen and myelin thickness again dropped (Fig. 3e, 3f).

**Fig. 3.**
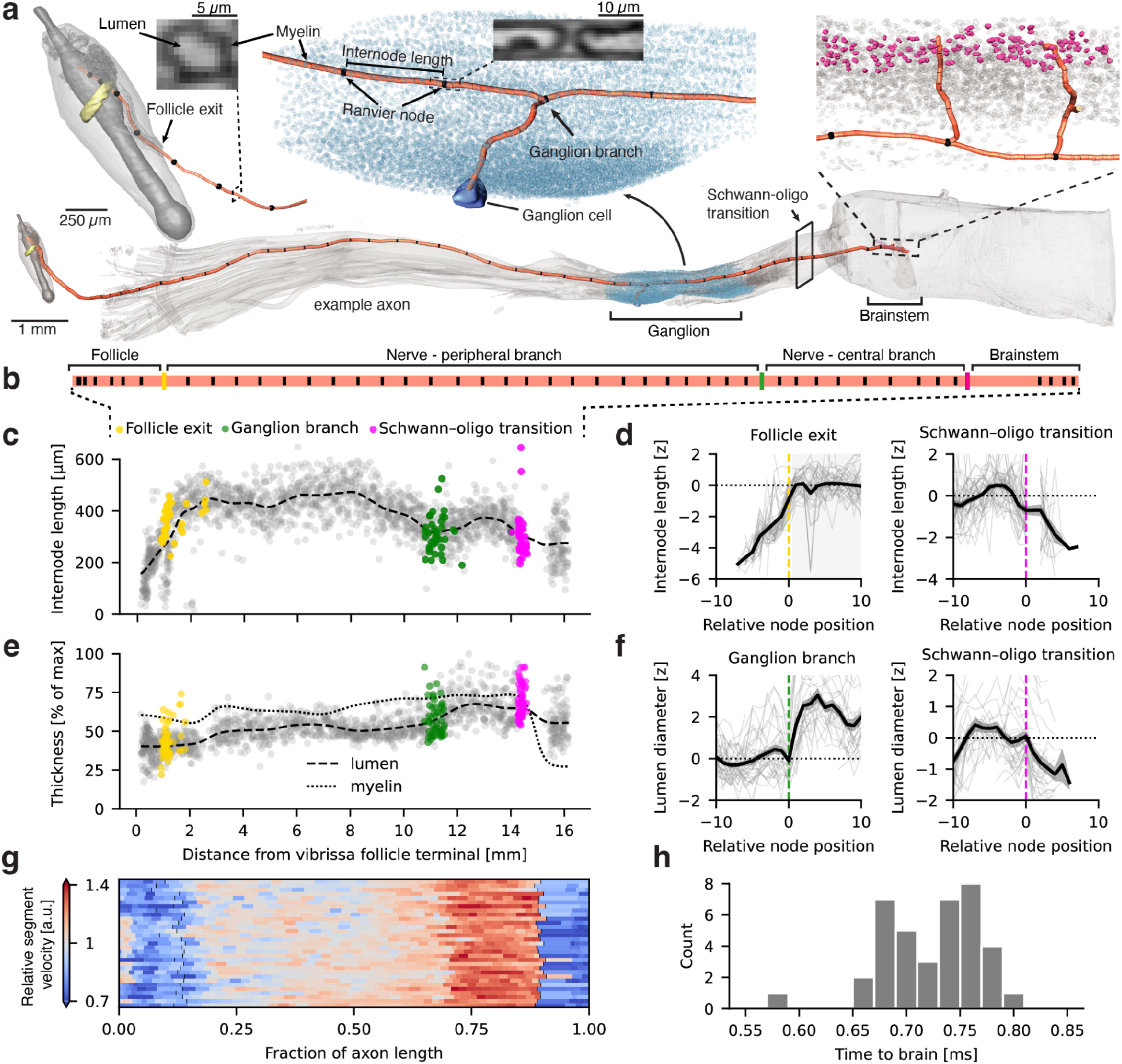
Trigeminal vibrissa afferents relay sensory information via a stereotyped signaling architecture. **a,** Reconstructed example axon (orange) with nodes of Ranvier (black) in context with the entire trigeminal nerve. Major anatomical landmarks include the follicle, ganglion (ganglion nuclei in transparent blue) where a branchlet leaves the main axon and the transition from Schwann cell to oligodendrocyte myelination, which is marked by an aligned node of Ranvier in all axons. **b,** Schematized example axon with nodes of Ranvier indicated (black lines). Nodes of Ranvier that mark follicle exit, ganglion branch and Schwann-oligo transition are highlighted in yellow, green and magenta respectively. **c,** Internode length of axon segments along the trigeminal nerve, displayed as distance from vibrissa follicle terminal. Datapoints are individual internodal axon segments. Dashed black lines are kernel density weighted averages of individual datapoints with 250 µm smoothing. **d,** Mean internode length (black line) aligned to the follicle exit and Schwann-oligo transition displayed as z-scores. Grey lines are individual axons. Datapoints are individual internodal segments. (n = 39 axons). **e,** Lumen diameter (individual data points) and myelin thickness (average across all axons) per internodal segment displayed as % of the maximum value across all axons. Datapoints are the average per internode segment (n = 39 axons). Dashed black lines are kernel density weighted averages of individual datapoints with 250 µm smoothing. **f,** Mean lumen diameter (black line) aligned to ganglion branch and Schwann-oligo transition displayed as z-scores. Grey traces indicate individual axons. **g,** Relative estimated conduction velocity as fraction of total axon delay/fraction of total axon length per internode segment. Rows are axons. **h,** Histogram of estimated conduction delay until reaching the Schwann-oligo transition, which marks the transition from periphery to brain (n = 39 axons).

By combining the g-ratio (lumen diameter/fiber diameter) and spacing of Ranvier nodes, we estimated the conduction velocities per internode segment ^41–43^. To assess the stereotypy of the inferred-conduction architecture along the nerve, we normalized estimated-velocity per axon and plotted their relative values per internode segment. All axons shared the same underlying path length dependent conduction changes and were highly correlated with another (Fig. 3g, Extended Data Fig. 5). Accumulating the estimated node-to-node conduction delay per axon indicated an average transmission delay of 0.7 ms from follicle to brainstem, with a wide (200 μs) temporal scatter (Fig. 3h); a number which aligns well with measured response delays of PrV neurons upon vibrissa deflections ^45^. We note however, that these absolute numbers reflect estimations.

We conclude that vibrissa afferents share a highly stereotyped conduction architecture from body-to-brain, which presumably shapes the robustness and temporal acuity of trigeminal responses ^8–10^.

## Axonal geometry predicts fast and slow club-like mechanoreceptor afferents

The vibrissa follicle is innervated by morphologically distinct mechanoreceptors, including Merkel, lanceolate, Ruffini and club-like afferents ^5,6,18,25,26,29^. We were able to comprehensively reconstruct more than 1.6 cm individual axonal path length for Merkel, lanceolate and club-like mechanoreceptors but, due to their small caliber, not Ruffini. We characterized these mechanoreceptors based on their geometry-inferred axonal conduction properties (Fig. 4a). This allowed us to unravel, by type, the contributions to overall brainstem conduction relay (Fig. 3h). Remarkably, we found only club-like afferents among the largest somata and fastest axons (Fig. 4b, c). This was true both for soma-connected afferents (club-like = 14, lanceolate = 4, Merkel = 7; only 25 out of 53 somata belonging to C2, C1 and D2, had mechanoreceptor type identified; Fig. 4c) and for axons in general, where club-likes mean estimated-velocity is distributed bimodally (Hartigan’s dip = 0.1, p = 0.04; total = 21; fast = 11, slow = 10). Estimated conduction differences appeared to be primarily driven by axon diameter and myelin thickness, while ranvier node spacing was more consistent across types (Extended Data Fig. 6). We used the estimated-velocity distribution mean of club-likes to classify them and found that follicle terminals of fast (> 39 m/s) but not slow club-likes, are clustered towards each end of the C-shaped ringwulst, the collagen rich structure where their endings are embedded (Fig. 4d). A similar pattern was found with velocity estimates using only brainstem axonal segments from our higher resolution dataset, while Merkel and lanceolate endings showed no estimated-velocity related follicle targeting (club-likes = 39; Extended Data Fig. 6). In the same line, we found that the distribution of club-like somata (n = 14) and branch starts (n = 21) tends to differ along the ganglions’ rostro-caudal axis (Fig. 4e), with fast club-like being more likely found rostrally. Last, we visualized the absolute conduction velocities of each afferent type, segment by segment and end-to-end, and ordered them according to their predicted signal arrival times at the brainstem (Fig. 4f). Our result suggests that the signal conveyed to the brain by club-likes tends to arrive first and last, while signal conveyed by lanceolate and Merkel afferent arrive in between.

**Fig. 4.**
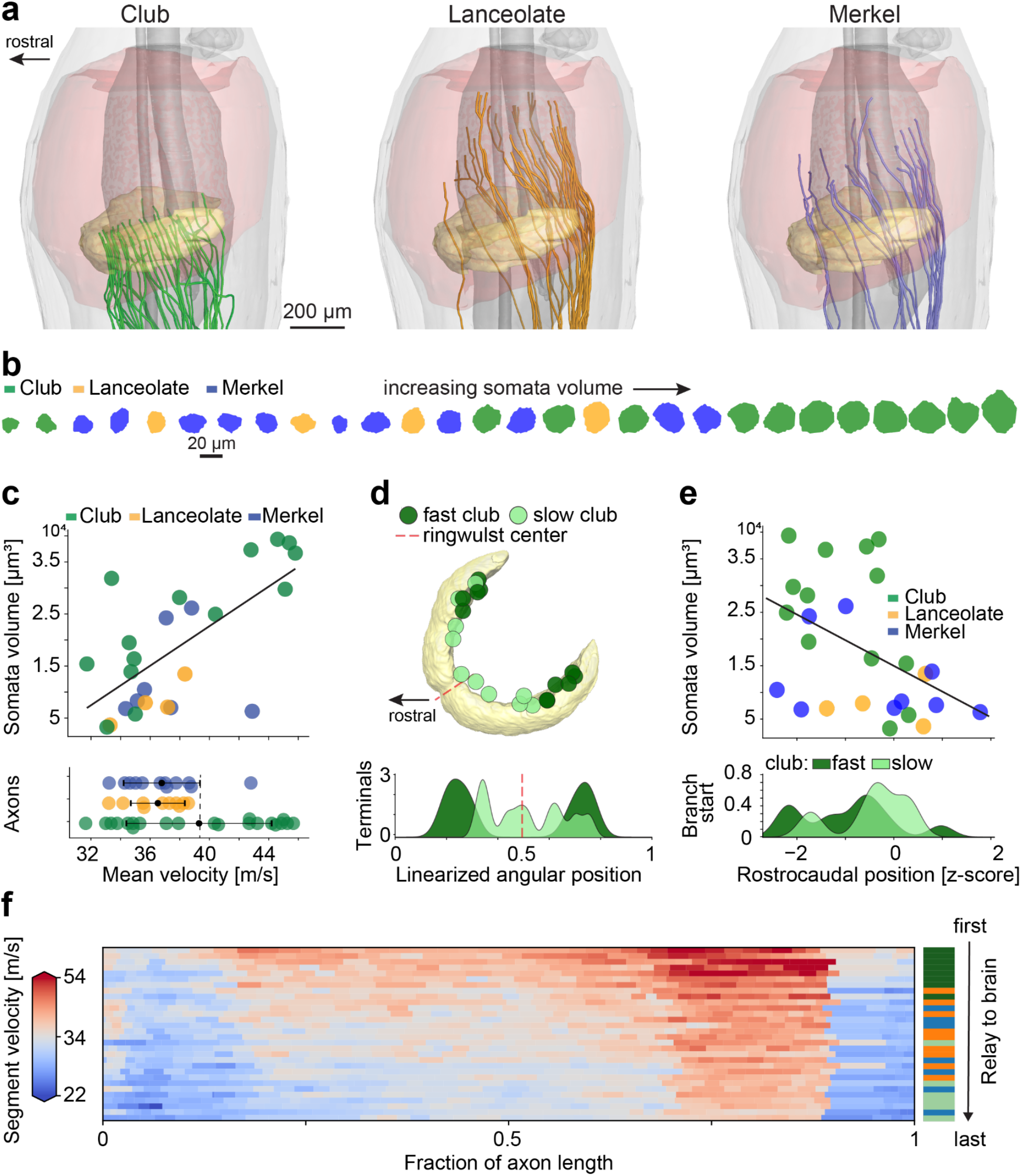
Fast and slow club-like afferents predicted from projectome features. **a,** Side-view rendering of club-like, lanceolate and Merkel mechanoreceptors belonging to a C2 follicle. Orientation indicated. **b,** Cross-sections of pseudo-unipolar somata ordered by their volume and colorcoded by mechanoreceptor type. **c,** Top: Somata volume against their axonal mean estimated-velocity (r = 0.67, p = 0.0002). Club-like somata drag the correlation (club r = 0.8; p = 0.0009, n = 14; Merkel + lanceolate Pearson’s r = 0.22; p = 0.49, n = 11). Bottom: mean estimated-velocity distribution of segmented axons across types. Hartigan’s test: club-like dip = 0.1, p = 0.04 (n =21). **d,** Top: Distribution of fast and slow club like mechanoreceptors around the whisker’s shaft. Rinwulst overlaid. Bottom: linearized representation of mechanoreceptor types distribution. The red dashline corresponds to the ringwulst center, zero to the ringwulst opening center. Fast and slow club-like (n = 11, 10; Hartigan’s dip-fast = 0.19, p-fast = 0.0002). Gaussian kernel density estimates were computed using a bandwidth of 0.15 times the standard deviation of each group. **e,** Top: somata volume against their rostro-caudal position in the ganglion, normalized by follicle (Pearson’s r = −0.46, p = 0.02; n = 25). Somata are color-coded by type. Bottom: distribution of fast and slow club-like somata branch start along the normalized rostrocaudal extension of the ganglion. One-tailed Mann-Whitney for fast club being more rostral than slow club: z= 1.62, p = 0.052 (n = 21). Kernel density as in **d**. **f,** Absolute estimated conduction velocity per internode segment. Each row is one axon and rows are sorted by their cumulative delay time to brain (i.e. the Schwann-oligo transition). Right: colorbar with afferent mechanoreceptor identity: club fast (dark green), club slow (light green), lanceolate (orange), Merkel (blue).

Put together, our analysis of axonal geometry predicts club-like mechanoreceptors transmit to the brain via two spatio-temporal channels, a fast (concentrated near the ringwulst ends) and a slow one (scattered around the ringwulst center). Merkel and lanceolate instead, showed similar average estimated-conduction features. These results suggest that the scattered relay of sensory information to the brainstem can be explained by the difference between mechanoreceptor types.

## Brainstem projections set up heterogeneous afferent type maps

Afferent types showed differences in end-to-end conduction properties but how do they map onto central targets, i.e. PrV barrelettes? For 127 afferents (3 animals, 5 vibrissae) we could reconstruct >1.6 cm path-length per axon, such that axons reached from their peripheral targets into the brainstem. By alignment of our XPCT and XNH datasets we were able to then match axons across scales, which allowed us to reliably reconstruct fine, PrV targeting branches of these identified afferents from high-resolution imaging data (Fig. 5a). In all axons that fully traversed the dataset we identified multiple en-passent branches that protruded from the main-axon, hereafter referred to as *main-branches* (Fig. 5b), confirming earlier single-afferents tracing ^27,28^. Population analysis of these afferents suggested that branches were not random, however, but followed a systematic pattern: 1. per axon, branches were spaced far apart 2. across axons, overall branchpoint locations were autocorrelated and 3. when the appearance of first and second branchpoints were ranked across axons, the resulting orders were correlated (Extended Data Fig. 7). Across afferent types, the number of main-branches was constant, but club and lanceolate types differed from Merkel by more sub-branches per main branch (Fig. 5b).

**Fig. 5.**
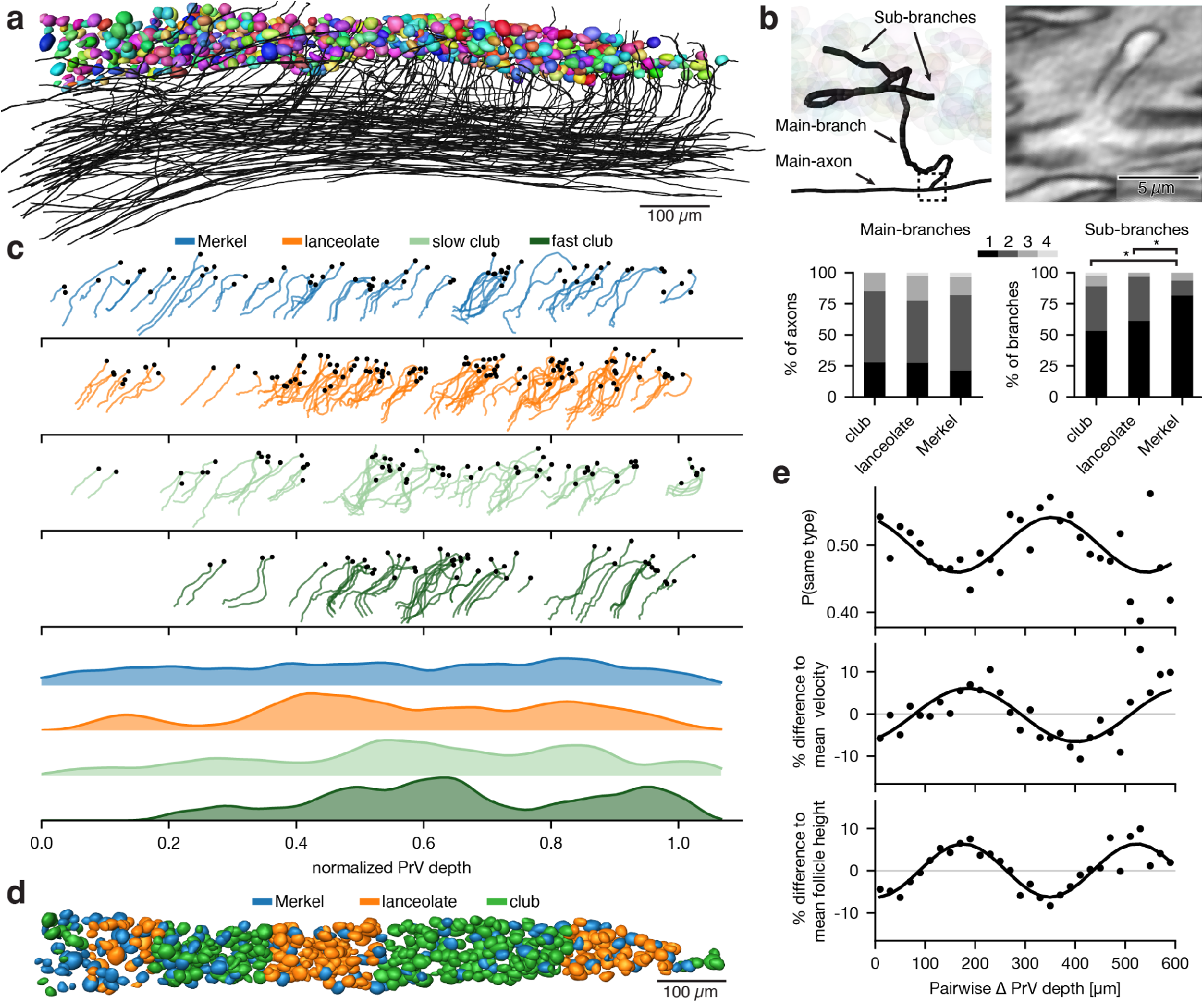
Afferent type projections set up a heterogeneous and alternating brainstem-follicle-map. **a,** Reconstructed C2 barrelette nuclei and trigeminal vibrissa afferents. Identified afferents innervated the PrV brainstem barrelette with on average two *en-passent* main branches per axon. Nuclei are rendered at double size for improved visibility. **b,** Individual main-branches that protruded from the main-axon occasionally made sub-branches before myelination terminated. Across types, the number of main-branches per axon were constant but club and lanceolate types differed from Merkel by sub-branching (Kruskal-Wallis H = 6.61, p = 0.037; post-hoc Holm: club-Merkel p = 0.03, lanceolate-Merkel p = 0.036). Fast and slow club subtypes did not differ from another. **c,** PrV targeting by identified afferent types (n_axons_: Merkel = 29, lanceolate = 43, fast club = 18, slow club = 27). Branch drawings show individual branch-ends (n_endings_: Merkel = 67, lanceolate = 110, fast club = 50, slow club = 69) and histograms show densities of average main-branch targets (n_main branches_: Merkel = 58, lanceolate = 84, fast club = 35, slow club = 50). Merkel type projections distributed evenly along PrV depth while lanceolate and club types showed preferred target regions (deviation from uniform distribution; merkel: p = 0.99, lanceolate: p = 0.003, fast club, p = 0.02, slow club: p = 0.04). **d,** Barrelette nuclei color coded according to local afferent type targeting profiles to visualize putative responses: Merkel (blue) are represented throughout according to their local proportion and club-like (green) and lanceolate (orange) alternate according to their local dominance. Nuclei are shown at double volume for improved visibility. **e,** PrV targeting of lanceolate and club-like afferents alternated. Top: The probability of encountering the same type at pairwise PrV depth separations (lanceolate and club-like only, n = 234 endings, 90 axons). Center and bottom: Pairwise differences of all afferent estimated-conduction velocity and terminal follicle height displayed as deviation from the mean (n = 322 endings, 127 axons for both). Data is displayed in binned means; trend lines refer to best-fitting cosine; top to bottom: p = 0.013, p = 0.0015, p = 0.0005 all based on axon-level permutation tests.

In Fig. 5c, we visualized the pooled targeting profile of the afferent ensemble relative to PrV depth, color coded by type. Merkel afferents sorted onto the PrV in a flat distribution with no evidence for preferred territories (p = 0.99, flatness test). In contrast, lanceolate and both club-like subtypes appeared to innervate with preferences for certain PrV depths (lanceolate: p = 0.003, fast club: p = 0.02, slow club: p = 0.04, flatness test). The distributions of club subtypes and lanceolate were reminiscent of another but targeted PrV with slight offsets. To assess club and lanceolate targeting alternation, we calculated the probability to encounter the same afferent type by PrV depth separation (Fig. 5e). Indeed, the resulting pattern was best described by a cosine fit (p = 0.013, axon-level permutation test). This was true for club vs lanceolate endings but worked best for club vs rest (Extended Data Fig. 7). Because club-like afferents differ from other types by their terminal height in the follicle and by conduction velocities (Fig. 3a, 3c), we also assessed how these variables change along the brainstem. To this end, we calculated pairwise differences of both these variables along PrV depth. This reproduced the cosine trend of type-alternations, suggesting covariation of follicle height representation and conduction relay along the rostro-caudal brainstem axis (Fig. 5e). To visualize putative type-based response transformations in the barrelette, we mapped colors onto barrelette cell nuclei according to the pattern described by their projection profiles: homogenous Merkel throughout (blue), and club and lanceolate according to their local dominance (green and orange respectively), which resulted in a heterogenous and alternating type-map (Fig. 5d).

Together, our analysis suggests that vibrissal afferent types target the brainstem with distinct branching patterns and alternating regional preferences, resulting in a functionally heterogeneous map of the follicle in the brainstem.

## Discussion

We densely reconstructed body-to-brain vibrissa projections in their entirety covering the centimeter-scale of the mammalian trigeminal nerve. Our comprehensive analysis revealed that across but not within-vibrissa (organ) somatotopy extends throughout the whole system and that projectome features alone can retrieve vibrissa identity. We end-to-end described afferents’ axonal geometry from which we inferred conduction properties. We found stereotyped relative conduction changes along the trigeminal nerve and absolute conduction differences across mechanoreceptor types, but also among club-likes. Types and subtypes also differed in follicle and brainstem targeting.

Tactile sensing emerges from complex interactions between the environment, mechanosensory afferents, their accessory structures, and the brain. In mammals, elucidating the wiring between the periphery and the brain thus requires 1) the spatial resolution to precisely reconstruct densely intermingled axonal projections, 2) visibility of surrounding non-neuronal tissue context and 3) the imaging coverage to encompass the projections’ large extension. Volumetric electron microscopy provides dense, ultrastructural information, albeit restricted to millimeter-scale volumes ^2–4^. Optical microscopy can cover centimeter-scale volumes, but generally requires sparse labeling to distinguish tightly intermingled axons and it is constrained by anisotropy ^12,46^; but see ^47^. Synchrotron X-rays, instead, simultaneously deliver dense, isotropic information at the submicrometer scale that enables a detailed description of axonal geometry and coverage of the centimeter-scale extent of peripheral projections embedded into tissue context. X-ray imaging has already granted insights into millimeter-sized neuronal structures that were previously difficult to access due to their size or tissue composition ^13,17,16,18,48^. Our study provides the first X-ray based centimeter-scale neuronal reconstruction. Limitations of X-ray based reconstructions, however, commonly reside in lack of synaptic resolution or ability to label molecular profiles, but see ^13,49^. Key to achieving our comprehensive sensory projectome were advances in sample preparation, staining, the combination of two synchrotron sources, and post-processing strategies, which we documented in this paper. Our reconstruction included not only segment-to-segment axon-level geometry but also that of contextual accessory structures such as the vibrissa or the follicular ringwulst, which provides additional anatomical and functional meaning to the wiring ^18^. We distinguished the end-to-end trajectories of peripheral afferent ensembles belonging to different organs and, wire-by-wire, those of mechanoreceptor afferents that innervate different parts of the same organ and branch distinctively in the ganglion and brain. Similar approaches combining coarse-scale X-ray imaging followed by fine-scale X-ray imaging of neuronal populations can power an increasingly holistic reconstruction approach for the study of mammalian body–brain organization.

Sensory systems impose a first set of spatial and temporal constraints that determine the characteristics of information delivered to the central nervous system ^50^. Our study explored the extent of those constraints in the first-order trigeminal pathway and evaluated the share of information that is structurally inherent to the projectome. In regard to spatial constraints, the initial step of that evaluation was to validate our reconstruction by retrieving the known vibrissa-to-barrelette architecture ^22,23^, for which we exclusively relied on first-order projections. Owing to the possibility of following dense ensembles of sensory afferents end-to-end, we determined that this topography is preserved almost continuously by the relative trajectories of axons and found converging evidence for the less-established ganglion topography ^38–40^. Critically, we were able to infer vibrissal identity solely on the basis of projectome features (axon trajectories and branch positions), suggesting that somatotopic information is largely preserved as a spatial feature of the projectome, imposing a first constraint on information transfer to the brain.

Unlike the across-vibrissae representation, the angular within-vibrissa arrangement of afferents follows a different fate. Afferents’ relative positions reorganize almost completely along the trigeminal nerve, and we found no evidence of the re-emergence of an ordered angular arrangement at the level of brainstem branches. This suggests that, unlike the encoding of the mystacial pad, the encoding of self-motion ^29,31^ and deflection direction^6^ may instead rely on interactions at the cellular and synaptic levels to inform thalamic representations ^51^.

The early vibrissal system is well-known for its temporal acuity, where afferents robustly encode high-frequency stimuli such as textures with microsecond level precision ^8–10^. These precise sensory capabilities likely depend on similarly precise anatomical underpinnings. In our data, we observed highly stereotyped changes in the inferred-conduction architecture from body-to-brain. This architecture was shared across all axons and may play a key role for robust (sensory) relay ^52^. While our paper is not the first to describe structural variations along axonal trajectories ^44,53–55^, the degree of this anatomical precision granted by our whole-afferent analysis approach was unexpected to us. These findings align well with recent evidence that nervous systems invest heavily in precise wiring to regulate timing ^44,55–58^. Placing Ranvier nodes in short intervals is presumably energetically costly, yet appeared as a feature of trigeminal vibrissa afferents. Likely such short internodes stabilize propagation of mechanically evoked action potentials to ensure robust signal relay from body-to-brain ^53^.

Single axon-recordings have established club-likes as the temporally most acute afferent type ^5^. Our conduction property characterization of club like afferents aligns well with these views, and may constitute an anatomical underpinning of this high-acuity afferent type. We note, however, that absolute velocities in our analysis are only estimates and that our conclusions mainly rely on their relative differences and order of magnitudes. Further, phototagging experiments indicated presence of low and high latency units amongst club-like and lanceolate afferents ^30^, which could be explained by the two temporally distinct club-like populations. We suggest that by fine-tuning sensory relay of functionally distinct types, the early sensory system adds further pre-processing before synaptic integration ^59^. Together, our analysis revealed that trigeminal afferent type differences are partially driven by axonal conduction properties. While axonal caliber is commonly used to classify afferents of the dorsal root ganglia family^50^, most other current cell-typing approaches rely on morphological, physiological, transcriptomic or connectomic features ^60^. End-to-end axon analysis may further broaden the canon of what makes a neuronal cell type.

Rodents use vibrissae to navigate, and determining horizontal object positions is thought to rely on active touch by controlled vibrissa protraction and retraction ^61^, called ‘whisking’. Self motion is encoded in afferent (specifically Merkel) responses ^29,31^, while club-likes have been shown to predominantly respond to object touch ^7^. Latency from whisking onset to object touch may provide a neuronal readout for the distance to objects in the horizontal plane ^32^, presumably by means of comparing Merkel and club-like responses. The neural correlates of self-motion and object touch are separated until thalamus ^62^, before they get (partially) mixed at level of cortex ^63,64^. Our end-to-end mapping delineated regional preferences for club-like afferents at the level of brainstem projections. We suggest this coarse separation of afferent projections may serve as a first-order substrate of such parallel passive touch and self-motion processing channels along the trigeminal pathway.

Our end-to-end tracing of sensory afferents revealed an unexpected amount of anatomical finesse along the body to brain path. By revealing afferent architecture in the relevant biosensory context, projectome mapping techniques will alter our understanding of the relationship of body and brain.

## Acknowledgements

We thank Andreea Neukirchner, Konstantin Strauss and Undine Schneeweiß for technical assistance and Miguel Concha-Miranda for feedback on analysis. Kun Song, Smaro Soworka and Moritz Helmstaedter for discussion on staining and sample milling. Fabian Westermeier, Jordi Carstens, Eva Campenhausen for support at DESY. Nico Scheidegger for support in denoising. Claire Seydoux and Lionel Andre for support at ID16A. Joerg Hammel for support with microCT imaging. We acknowledge DESY, a member of the Helmholtz Association HGF, for providing experimental facilities. Parts of this research were carried out at PETRA III, and we thank Fabian Westermeier for assistance in using the P10 GINIX endstation. DESY beamtime was allocated for proposal I-20240117, I-20230687 and I-20250046. We acknowledge the European Synchrotron Radiation Facility (ESRF) for provision of synchrotron radiation facilities under proposal number LS-3401 and LS-3539. We acknowledge support by the Open Access Publication Fund of Humboldt-Universität zu Berlin.

## Author contributions

Conceptualization: B.G., M.M. and M.B.; methodology and materials: B.G., M.M., P.L., J.A., P.M., W. C., M.E., P.C., T.S. and M.B.; investigation: B.G., M.M. and M.B.; formal analysis: B.G., M.M. and M.B.; writing: B.G., M.M. and M.B. with contributions by all authors; supervision: M.B.; funding acquisition: B.G., M.M., T.S., M.B.

## Data and materials availability

Upon peer-reviewed publication compressed raw data, segmentation data and analysis code will be made publicly available. Uncompressed raw data will be made available upon request to the corresponding author.

## Methods

### Animal specimen

All mice (C57BL/6 strain) were killed according to German law for animal welfare. Procedures were approved by the Humboldt University (T HU-02/25) and animals were killed according to the specific animal experimentation granted. Mice were male, P31 (GM25_10 and GM25_17) and female, P28 (GM24_200 and the mouse head for whole-pathway segmentation in Fig. 1) housed in regular 12h/12h light/dark cycles with water and food ad-libitum. Animals were first anaesthetized by isoflurane inhalation and then killed by injection of an urethane overdose. After cardiac arrest, animals were transcardially perfused with 45 ml ice cold buffer composed of 0.15 M sodium-cacodylate buffer (Cac) (Serva) and 0.15 mg/ml heparin (Sigma Aldrich) at pH 7.4, followed by 25 ml fixative composed of 2.5% paraformaldehyde (Sigma Aldrich), 1.25% glutaraldehyde (Sigma Aldrich), 0.08 M Cac, 2 mM CaCl_2_ (Sigma Aldrich) at pH 7.4. Subsequently, heads were removed from the body, cut along the midline, and stored in the same fixative at 4 °C for 24 h.

### Vibrissa-nerve-brainstem dissection

The vibrissa-nerve-brainstem samples were extracted the day following the perfusion. The hemi-heads were placed with the medial side up in a petri-dish filled with 0.15 M Cac and midbrain and cortex were generously removed from the skull keeping the brainstem and trigeminal nerve intact. Next, we made an incision into the skin of the cheek surrounding the whisker pad and carefully removed skin to locate the trigeminal nerve which enters the head through the infraorbital foramen. Keeping the vibrissa pad intact, we removed bone medially from the infraorbital foramen to isolate and follow the trigeminal nerve from the face to the brainstem. Using micro-spoons, we carefully removed the nerve and brainstem from the skull which were then only connected to the whisker pad. Next, we placed the whisker pad lateral side down and located the target vibrissa follicles and cut all trigeminal nerve connections except these. Using fine forceps and an iris micro-scissor, we then extracted the follicles from the tissue. Finally, we trimmed down the brainstem to a ∼2 - 2.5 mm side length cube containing the trigeminal nuclei, tract and nerve. All dissections were performed with the sample fully submerged in 0.15 M Cac and under stereomicroscopes. The extracted vibrissa-nerve-brainstem sample was subsequently stored in 0.15 M Cac at 4 °C for 4 – 24 h.

### Sample staining and embedding

To enhance X-ray contrast of axons, we stained our sample with a modified protocol of large-sample staining for electron microscopy ^35^. Specifically, we made changes to these protocols to improve transmission during X-ray imaging which allows better exploiting phase-effects in synchrotron X-ray imaging. We first systematically tested variations of staining protocols using different chemical concentrations, incubation times, incubation volumes and container configuration for staining reactions. Here, we report our final iterations which gave optimal results. After staining the GM24_200 sample we however made small changes to the protocol and thus report two staining strategies.

Staining was performed in 50 ml glass vials with 8 – 30 ml incubation volumes. To ensure the long and thin samples would stay straight during staining, we 3D printed staining cages with perforated walls in which staining was performed. These cages were 25 x 3.5 mm (length x inner diameter) with 1 mm hexagonal holes arranged in a hexagonal pattern, which ensured unrestricted diffusion of staining agents. We stained multiple iterations of samples.

### GM24_200 sample

The staining procedure was as follows: (1) 1% OsO4, 0.15 M Cac (Serva) at room temperature for 24 h, (2) 0.15 M Cac pH 7.4 at 4 °C for 4 h, (3) 2.5% ferrocyanide (Sigma Aldrich) in 0.15 M Cac at 4 °C for 17 h, (4) 2x 0.15 M Cac pH 7.4 at room temperature for 24 h, (5) Millipore H2O at room temperature for 2 h. All steps were performed in at least 8 ml incubation volumes and in the dark without shaking.

After staining, samples were dehydrated and embedded in resin cylinders. In short: Samples were placed in 25/50/75/100% ethanol (Sigma Aldrich) in Millipore H_2_O, 25/50/75/100% acetone (Sigma Aldrich) in ethanol both at room temperature for 1 h per step, 25/50/75% epon resin (Sigma Aldrich) in acetone at room temperature for 3 h per step, 95% epon resin in acetone at 4 °C for 24 h and 100% epon resin at 4 °C for 24 h.

Epon resin was prepared with 5.9 g Epon medium, 2.25 g DDSA, 3.7 g MNA and 205 µl DMP. After this final resin infiltration step, the samples and staining cages were removed from the glass vials and placed in a small plastic dish filled with freshly prepared 100% epon resin.

### GM25_10 and GM25_17 samples

The staining procedure was as follows: (1) 1% OsO4, 0.15 M Cac at room temperature for 24 h, (2) 0.15 M Cac pH 7.4 at 4 °C for 4 h, (3) 2.5% ferrocyanide in 0.15 M Cac at 4 °C for 22 h, (4) 0.15 M Cac pH 7.4 at room temperature for 4 h, (5) 1% OsO4, 0.15 M Cac at room temperature for 6 h, (6) 0.15 M Cac pH 7.4 at 4 °C for 17 h, (7) 0.15 M KCl for at RT for 4-8 h, (8) 0.15 M KCl, 2% Uranyl acetate (UA) at 4 °C overnight, (9) 0.15 M KCl, 2% Uranyl acetate (UA) at 50 °C for 4 h, (10) 0.15 M KCl at room temperature for 2 h. All steps were performed in at least 8 ml incubation volumes and in the dark without shaking. The UA solution was filtered through syringe filters before use. All solutions were prepared fresh.

After staining, samples were dehydrated and embedded in resin cylinders. In short: Samples were placed in 25/50/75/100% ethanol (Sigma Aldrich) in Millipore H_2_O, 25/50/75/100% acetone (Sigma Aldrich) in ethanol both at room temperature for 1 h per step, 25/50/75% LX112 resin (Sigma Aldrich) in acetone at room temperature for 3 h per step, 95% LX112 resin in acetone at 4 °C for 24 h and 100% LX112 resin at 4 °C for 24 h.

LX112 resin was prepared with 15.6 g LX112 medium (Ladd research), 4.7 g Nonenyl Succinic Anhydride (NSA) (Sigma-Aldrich), 9.7 g Methyl-5-Norbornene-2,3-Dicarboxylic Anhydride (NMA) and 0.6 g accelerant N-Benzyldimethylamine (BDMA). We first combined the components LX112 medium, NSA and NMA in a falcon and mixed them for 5-10 min. Subsequently we added the BDMA accelerant and continued mixing for another 5-10 min. After this final resin infiltration step, the samples and staining cages were removed from the glass vials and placed in a small plastic dish filled with freshly prepared 100% LX112 resin. For each step, resin was always prepared fresh.

After resin infiltration, we removed the samples from the staining cages and vertically inserted them with the follicle facing up in a resin filled plastic tube with 3.2 mm diameter. Excess air bubbles surrounding the sample were removed with a metal wire. Finally, samples were cured vertically at 60 °C for 48 – 72 h.

The whole head of a 4-week-old mouse was stained in 1% Lugol’s solution (Morphisto, Cat. #10255) buffered in 0.1 M phosphate buffer (PB) for 1 week at room temperature on a shaker. To remove access staining solution, the sample was washed in 0.1 M PB overnight preceding the micro-CT scan.

### Sample trimming

For higher-resolution XNH imaging at the ID16A beam line at ESRF, we trimmed samples to target regions in the PrV and ganglion. We also trimmed out follicles and nerve regions for re-imaging with XPCT at GINIX, DESY to improve signal-to-noise ratio in selected areas. First, we cut the 25 mm sample into three pieces and glued these onto aluminum pins.. Next, we trimmed away resin and tissue with a diamond head using a customized Leica EM TRIM2 (Leica, Germany) trimming machine. We guided the trimming procedure by micro-CT imaging. The resulting samples were 1 – 1.2 mm in diameter and were subsequently re-embedded in 1.5 mm polyimide Kapton tubes (Zeuss, USA) in freshly prepared epon or LX112 resin (depending on the resin previously used for the respective sample) and cured for 72 h at 60 °C. The resulting resin cylinders were glued onto aluminum pins (XHuber, Germany) which were equipped with small resin plateaus to avoid direct aluminium pin-sample contact.

### Micro-computed tomography (micro-CT)

We checked integrity and staining quality of follicle-nerve-brainstem samples by micro-CT imaging with a standardized YXLON FF20 CT system (YXLON International GmbH, Hamburg Germany) equipped with a Perkin Elmer Y Panel 4343 CT detector and 190 kV nano focus transmission tube. For short quality-check scans 900 images were continuously acquired across 180° at 85 kV, 50 µA and 1 s exposure time. For longer samples integrity scans, 2000 – 4000 images were step-wise acquired across 360° with 85 kV, 50 µA and 2 s exposure time. Tomographic reconstruction was performed using the built-in YXLON reconstruction software with standardized settings.

To acquire an overview of the entire mouse head scan, we air dried a mouse head and placed it into a 15 ml falcon tube, which was mounted onto the micro-CT manipulator device. The whole-head micro-CT scan was acquired with a standardized Easytom XL micro-CT scanner (RX solutions). Tomographic reconstruction was performed using the built-in RX solution reconstruction software.

Micro-CT imaging for post-hoc sample trimming was performed using a standardized Zeiss Xradia 510 versa with 1 s exposure time. Tomographic reconstruction was performed using the built-in Zeiss reconstruction software with standardized settings.

### X-ray phase-contrast tomography (XPCT)

We obtained XPCT data at the GINIX endstation of the P10 beamline, Petra 3 storage ring of DESY (Deutsches Elektronen Synchrotron) in Hamburg, Germany. Volumetric data was acquired by propagation-based X-ray phase-contrast tomography with an unfocused, quasi-parallel synchrotron beam (PB) at the GINIX endstation with a variable photon energy E_ph_ from 9 to 25 keV, selected by a Si(111) monochromator. Projections were recorded using a microscope detection system (Optique Peter, France) with a 14-µm-LSO scintillator (ESRF, France) and a 10× magnifying microscope objective onto a sCMOS sensor (pco.edge 5.5, PCO, Germany). This configuration enables a field of view (FOV) of 1.6 mm × 1.4 mm for each projection, sampled at a pixel size of 650 nm. The continuous scan mode of the setup allows the acquisition of a tomographic recording with 3000 projections over 360° in less than 4 min (1.75 min total exposure time). After recording of the tomographic dataset, dark field and flat field images were acquired. The entire follicle-nerve-brainstem sample was captured in 19 vertically overlapping (∼20% overlap) tomograms with little lateral displacement at 15 - 25 keV. Trimmed pieces of the follicle, nerve, ganglion and brainstem were re-imaged at 15 keV.

### X-ray holographic nano-tomography (XNH)

The ID16A-beamline at the European Synchrotron Radiation Facility (ESRF, Grenoble, France) is optimized for coherent hard X-ray imaging such as X-ray nano-holotomography or X-ray fluorescence imaging. The end station is located at about 185 m from the primary synchrotron source spot. The undulator of the beamline provides X-rays with two discrete energies (ΔE/E ≈1%), 33.35 keV has been used in this work. A pair of Kirkpatrick-Baez (KB) mirrors provides a secondary source spot of less than 20 nm. Projection images have been recorded with a CMOS-camera (Ximea, 6144 x 6144 pixels of (10 µm)^2^, immediate 3 x 3-binning has been applied). The sample environment of the ID16A-beamline was operated in cryo-conditions.

For measurements 2000 tomographic projections with 0.2 s exposure time have been recorded over a range of 180° with respect to the vertical axis. In order to achieve soft-tissue contrast, projection data were collected in the holographic regime (i.e. at Fresnel numbers on the order of 10^−4^). In order to appropriately sample all spatial frequencies, data were collected at three to four defocus distances, i.e. at three to four distinct Fresnel numbers. Details on the data reconstruction can be found in the next section. The GM25_10 and GM25_17 samples were imaged at 95 nm voxel size and the GM24_200 sample at 100 nm voxel size.

### Phase retrieval, tomographic reconstruction and stitching

The HoToPy library^65^ was used for phase retrieval and tomographic reconstruction of the XPCT datasets acquired at the GINIX. First, the raw detector images were corrected by dark subtraction and empty beam division. Phase images of the GM24_200 sample were retrieved by CTF reconstruction^66,67^ with pixel Fresnel number F = 0.25 and variable beta/delta = 0.5 to 0.01. Phase images of the GM25_10 and GM25_17 sample were retrieved by Tikhonov reconstruction ^68^with pixel Fresnel number F = 0.25 and variable beta/delta = 0.5 to 0.01. Auxiliary functions of the HoToPy toolbox refined the Fresnel number estimate and identified the tilt and shift of the rotation axis. For the tomographic reconstruction, HoToPy uses wrappers of the FDK algorithm implementation in the ASTRA toolbox ^69,70^.

For the XNH data, an iterative CTF-approach was utilized, as described in Yu et al. ^71^ and implemented in the beamline’s octave toolbox. Apart from phase retrieval, the HoToPy library provides auxiliary functions, which help to refine the Fresnel number or to identify the tilt and shift of the axis of rotation. Tomographic reconstruction was conducted using the nabu-toolbox (https://www.silx.org/pub/nabu/doc/index.html), with a delta-beta-ratio of 50.

Tomography data from both GINIX end station and ID16A were stitched with an implementation of the NRstitcher ^72^.

### Denoising

To improve visibility of neuronal detail in XNH data, we denoised tomograms with a self-supervised noise2inverse approach ^73^ following the adaptation for large XNH volumes by Laugros et al. ^74^. Specifically, we separately reconstructed the XNH tomography volumes from only odd and even projections. Then, we trained a neural network with 3D U-net architecture to predict the even-projection tomogram from the odd-projection tomogram. Under the assumption that the noise between the phases is independent but the projected image remains the same, the model predicts only the denoised image from the input image. To acquire the final denoised volume, the projection from the complete XNH data, i.e. both odd and even combined, was fed through the network. The model was trained for up to 100 epochs. To determine the epoch with the best denoising level, we applied checkpoints of the model of the different epochs to a subsection of the complete projections and chose the best epoch for each dataset by visual inspection. We used best visibility of small features and myelin sheath integrity as criteria. Subsequently, denoised volumes were stitched with the NRsitcher ^72^. Denoising was applied to the XNH dataset GM25_10 and GM25_17 (Extended Data Fig. 1).

### Manual neurite reconstruction

Axon paths were manually annotated with the skeleton tool of the webknossos (Scalable Minds, Potsdam) interface. Axon skeletonization was performed by two expert annotators M.M. and B.G.. A fraction of ∼10% randomly chosen axons were reconstructed twice and independently by both annotators to verify annotation accuracy. Resulting axons from both annotators were either indistinguishable and ended at the same positions, or mistakes could be unambiguously identified after visual inspection. Reconstructability of axons majorly depended on the visibility given by homogenous staining and high signal-to-noise ratio.

For each analyzed dataset we obtained multiple imaging volumes: 1. Entire vibrissa-nerve-brain data with XPCT, 2. High-resolution data of the trimmed out brainstem and ganglion with XNH, 3. Separate re-imaged follicle data with XPCT of the trimmed out follicles for improved signal to noise. First, axons were traced in the entire vibrissa-nerve-brainstem samples. By alignment of datasets we then matched axons across datasets and marked their corresponding splicing coordinates. The follicle dataset served as the ground-truth for axon types and follicle terminal angular position given the improved visibility.

### Automated axon segmentation

Myelinated axons were automatically segmented using machine learning. We built a custom segmentation pipeline for segmenting, merging, and processing segments. A model was trained on a manually annotated dataset of 2D patches in our image volume. Because predicted segmentations were two dimensional, they had to be merged across slices to yield a 3D segmentation.

For the segmentation, we used the Cellpose-SAM ^75^ model. Cellpose models are trained to predict both whether a pixel is part of a cell, as well as the direction towards the respective cell center from that pixel. Masked pixels pointing to the same center are assigned the same instance. The pretrained Cellpose models provided by the authors, accurately detect a wide range of cells with little or no further training. However, with our data, further training was necessary. For finetuning, we used the provided Python package (https://github.com/MouseLand/cellpose). The modified 3D network used a custom implementation. Its main difference is the training data augmentation and the learning rate scheduler: random scaling in range [0.8, 2] (padding through reflection or randomly cropping back to 320x320 pixels if needed), blurring and gaussian noise. Each augmentation was applied with a probability of 25 % independent of the other augmentations. The learning rate was a linearly decayed from the base learning rate to 0 after the final epoch. Hyperparameters were tuned using Optuna ^76^.

To merge the predicted segments into a 3D reconstruction, manual axon traces (skeletons) were used. For each axon, human annotators sparsely placed nodes along the length of the axon, skipping multiple slices. Nodes of skipped slices were inferred through linear interpolation. Then, all nodes across all axons were segmented. As segments are matched to nodes, they are implicitly matched to axons and no merging is necessary. Nodes were segmented in the plane of the cross section of the axon. The plane was inferred by computing the average direction from the node to its closest predecessor and successor nodes. The dominant component of this direction vector determines the cutting axis, meaning the segmentation plane is orthogonal to it. In a final step, nodes with missing or malformed segments were filtered out, resulting in a cleaned and final segmentation. Missing segments are such segments where the model predicted the background label at the position of the axon node. Malformed segments were determined by a set of statistics: Label sharing: If two nodes share the same label in a slice. Duplication: Interpolation may lead to an additional adjacent node in a slice. The interpolated node is filtered if one is manual, else only one interpolated node is kept. Branches: If an axon has multiple nodes (both interpolated or manual) in the plane and they are far apart, it is considered a branch edge case that is not defined. These cases are written in a separate list. Suspicious aspect ratio: If the aspect ratio is larger than 4. Extent off: Area to bounding box area is smaller than 0.35. Not convex enough: Area to convex hull ratio is smaller than 0.85. Area deviates too much: Area deviates from median by more than 3.5 standard deviations. Node center off: If the center of the node is too far away of the center of the segment (more than 3.5 standard deviations than the median offset). Too small: Area is less than 10 px. Nodes of Ranvier: Nodes that were marked as nodes of Ranvier by the annotator (i.e. there was no myelin sheather detectable).

As myelin is clearly visible in the synchrotron x-ray image, the segmentation included the myelin. Thus, to separate the myelin from the lumen of the axon, the Otsu method for thresholding ^77^ was used. Thresholding was applied to each segment independently.

Finally, the radii for the axons were computed by estimating the angle from the section plane *θ* of the axon by computing the direction to neighboring segments analogously to the cut-axis during segmentation. Approximating the axon as a cylinder, the radius is calculated with *r = sqrt(A cos(θ)/pi)*, where *A* is the pixel count of the segmentation mask. This was performed both with and without the myelin.

### Automated nuclei segmentation

Nuclei were automatically segmented using nnUNet^78^. nnUNet automatically provides a segmentation pipeline yielding accurate results with little manual configuration and preprocessing. We used the newer “ResEnc M” plan ^79^with 3D configuration to train our model on the whole training dataset without using any further splits (fold “all”). The training data consists of 3 three-dimensional bounding boxes with around 15 manually segmented nuclei each. For inference, the whole XNH dataset was tiled into 768×768×512 voxel patches. A three-dimensional contrast-limited adaptive histogram equalization (CLAHE) ^80,81^ with clip limit 0.005, kernel size of 16×16×16 and 256 bins was applied to each patch. This was also done for the training patches. To separate the different nuclei instances in the predicted segmentation, connected-components were given their own labels.

### Ganglion somata and branch start

A ganglion branch start was defined as the neurite protruding approximately perpendicular to the main axonal pathway. After this branchpoint we manually traced the neurite until it was either lost, cut or it reached the transition between the myelination onset and the axons’ initial segment. For the 53 branch starts that we connected to axon initial segments, we found that soma were on average 20 µm (SD: ± 13 µm) away from the myelin end. Branch starts that either did not reach into the soma-rich region within the ganglion or were no longer than 100 µm (or −1 SD) were excluded from analysis (mean branch length: 284 µm; SD: ± 184 µm). Pseudo-unipolar ganglion somata had on average 33.1 µm diameter (SD: ± 7.5 µm).

### Data visualization

Renderings of reconstructions were done with an extended version of Amira (Thermofisher Scientific, Zuse Institut Berlin). The mouse head in Fig. 1 was rendered in Dragonfly 3D world (Comet Technologies Canada Inc.). Figure layouts were prepared in Adobe Illustrator V 30.8.1 (Adobe).

### Data analysis

Data were analyzed with python 3.9 with openly available packages scipy, sklearn and numpy. In parts, we used the large language models ChatGPT Astra (openAI) and Claude Sonnet and Opus (Anthropic) to generate code for analysis and plots. All code was proofread and verified by humans. We used two-sided tests, unless specified otherwise.

### Afferents exclusion criteria and type classification

We excluded all axons that could not be annotated to their ending positions. Afferent types were classified based on a multidimensional scale, which comprised vertical ending territory (divided into ring sinus-, ringwulst- and cavernous sinus-level territories) and ending morphologies (visible root sheath entrance, glassy membrane adjacency, and trajectories toward the shaft). Based on these criteria afferent types were classified by their dominating characteristics as: Lanceolate afferents that target the ring sinus level region and terminate in vertically oriented fork-like endings that attach to the glassy-membrane and mesenchymal sheath with preference for caudal follicle regions (Fig. 4a, orange). Merkel afferents that target the ring sinus level region and pierce the glassy membrane before attaching to associated Merkel cells horizontally (Fig. 4a, blue). Club-like endings that exclusively terminate at the neck-pillow shaped ringwulst (Fig. 4a, green).

### Along-the-path linearization of afferents’ circular arrangement around the vibrissa shaft

Following Gerhardt et al. (2025) and to quantify the relationship between afferent terminal angular positions and axonal spatial organization along the trigeminal pathway, axonal trajectories were analyzed at successive interpolated sampling positions. At each position, the two-dimensional coordinates of axons in the coronal plane were extracted, excluding axons with missing spatial coordinates or terminal angle information. Principal component analysis (PCA) was performed on the spatial coordinates to identify the axis of greatest spatial variance, representing the principal direction of axonal distribution. Individual axonal positions were then projected onto this axis, yielding a one-dimensional representation of their spatial distribution. Linear regression was performed between the projected axonal positions and their corresponding terminal angles, expressed in degrees (0–360°). The Pearson correlation coefficient (r) and its associated p-value were calculated at each sampling position to quantify the strength and statistical significance of the relationship between terminal angular position and axonal spatial organization. This analysis was performed independently for each follicle, and the resulting correlation profiles were averaged across follicles.

### Afferent order along the nerve

To characterize changes in the spatial organization of afferent axons along the trigeminal pathway, the two-dimensional coordinates of the interpolated axons’ trajectory were used to assess their relative spatial arrangement. To quantify the preservation of axonal neighborhoods, the five nearest neighbors of each axon were identified using Euclidean distances between their two-dimensional coordinates at a fixed reference inside the follicle (i.e. where the angular position of axon terminals linearize). Axons with missing spatial coordinates were excluded, and self-neighbors were discarded. The resulting reference neighborhoods were compared with those calculated independently at each sampling position along the axonal trajectories, using the same nearest-neighbor procedure.

For each axon present at both the reference plane and the current sampling position, neighborhood preservation was quantified as the proportion of its five reference neighbors that remained among its five nearest neighbors at the current position. This was calculated as the number of shared neighbors divided by five, yielding a neighborhood overlap index ranging from 0 (no shared neighbors) to 1 (complete neighborhood preservation). The overlap indices were subsequently averaged across all eligible axons at each sampling position to obtain a spatial profile of neighborhood preservation along the pathway. Axons with missing spatial coordinates or terminal angle information were excluded from the corresponding sampling positions. Neighborhood preservation was calculated independently for each follicle, and the resulting profiles were plotted individually and summarized by their mean across follicles.

### Pairwise difference analysis between afferent terminals angles and nerve axons, ganglion branch starts or brainstem branch ends

Pairwise feature similarity was assessed by calculating the absolute angular difference between afferent terminals and the spatial distance between their corresponding axonal positions at the nerve entrance, ganglion branch starts, or brainstem branch ends. All unique axon pairs were considered, excluding self-pairs. Terminal angles were linearized by rotating the angular origin and normalizing angles to the 0–360° range. Pairwise angular differences were calculated as absolute differences between these linearized angles and grouped into six 60° bins. For each bin, the median spatial distance between axons was calculated. A linear regression was fitted to the binned medians to quantify the relationship between angular and spatial separation. Axons’ spatial coordinates belonging to different follicles were independently Z-scored and then pooled for the pairwise distance calculation.

To identify the angular origin providing the strongest angle–distance relationship, rotations were systematically evaluated in 4° increments. The optimal rotation was defined as the rotation yielding the maximum positive regression slope. Statistical significance was assessed using permutation tests (n = 1,000), randomly shuffling terminal angles while preserving spatial coordinates. Shuffling was performed independently within each follicle. At each rotation, observed slopes were compared with their corresponding shuffled distributions using one-sided permutation tests. Significance accounting for the search across rotations was additionally estimated by comparing the observed maximum slope with the distribution of maximum slopes obtained from the permutations.

### Construction of a common anatomical coordinate system for the trigeminal ganglion

To compare axonal positions across datasets and account for the relative misalignment of the samples within the tomographic volumes, a common anatomical coordinate system was established. We used four manually defined landmarks corresponding to the caudal and rostral ends of the trigeminal ganglion and its medial and ventral orientations. The rostrocaudal axis (Z) was defined as the normalized vector connecting the caudal and rostral landmarks, with positive values pointing rostrally. The midpoint between these landmarks was used as a reference to define the remaining anatomical axes. The mediolateral axis (X) was calculated from the vector connecting this midpoint to the medial landmark after removing its component along the rostrocaudal axis. This vector was normalized and inverted to orient negative X medially. Similarly, the dorsoventral axis (Y) was calculated from the ventral landmark after removing its projections onto the rostrocaudal and mediolateral axes, with negative Y oriented ventrally.

The three axes were subsequently reorthogonalized using cross products to construct an orthonormal, right-handed coordinate system (rotation matrix determinant = +1). Coordinates were first translated relative to the caudal landmark, which served as the origin, and subsequently rotated into the new coordinate system. The same translation and rotation were applied to axonal branch points, branch ends, and ganglion mesh vertices. The rostrocaudal length of each ganglion was additionally calculated as the Euclidean distance between its caudal and rostral landmarks.

To harmonize anatomical orientations across datasets, additional reflections were introduced where necessary. Before anatomical registration, the original tomographic Z-axis of datasets 0 and 2 was mirrored to account for their reversed orientation relative to the follicle. Following anatomical registration, the mediolateral axis (X) of dataset 1, corresponding to a left trigeminal ganglion innervating the left whisker pad, was mirrored to match the anatomical orientation of the remaining datasets (0, 2, 3, 4, and 5), which originated from the right whisker pads of two mice. This latter reflection was performed around the midpoint between the minimum and maximum axonal coordinates along the mediolateral axis. Whereas the anatomical rotation preserved handedness, each single-axis reflection reversed it (reflection matrix determinant = −1). Thus, although the initial anatomical reference frames were right-handed, the complete transformations incorporating a single reflection reversed handedness relative to the original tomographic coordinates. These transformations enabled comparisons of axonal spatial organization along anatomically equivalent mediolateral, dorsoventral, and rostrocaudal axes across ganglia.

### Hierarchical clustering of axons based on their spatial positions along the trigeminal pathway

To assess whether axons associated with different vibrissae could be distinguished based on their spatial organization along the trigeminal pathway, hierarchical clustering was performed using spatial features representing their positions in the nerve, trigeminal ganglion, and brainstem. These included the mean axonal positions in the nerve, branch start positions in the ganglion, and branch ending positions in the brainstem. Only axons for which brainstem branch endings had been quantified and corresponding nerve and ganglion positions were available were included. For axons with multiple quantified branches, spatial coordinates were averaged so that each axon contributed a single observation. This analysis was performed on C1, C2, and D2 axons, but not on D1 axons from the GM25_10 sample, for which brainstem data were unavailable.

Clustering was performed independently using dorsoventral features, mediolateral features, and both sets combined. Additionally, the spatial features of each anatomical level (nerve, ganglion, and brainstem) were analyzed separately. Each feature was independently Z-scored across axons to standardize its distribution and ensure equal weighting during clustering. Hierarchical clustering was performed using Ward’s linkage method and Euclidean distances between axons in the standardized feature space. Ward’s method iteratively merges clusters while minimizing the increase in within-cluster variance. The resulting hierarchical relationships were represented by dendrograms, with axons ordered according to their clustering structure.

The number of clusters was fixed at three (k = 3), corresponding to the three vibrissae included in the analysis, to allow direct comparisons of identity recovery across feature sets. Independently, the gap statistic was calculated to evaluate the intrinsic number of spatial clusters, comparing the within-cluster dispersion of the observed data with that expected under 100 uniformly distributed reference datasets.

To evaluate whether the recovered clusters corresponded to the original vibrissal identities, cluster assignments were matched to the true identities using the Hungarian algorithm, which maximized the number of correctly assigned axons. True dataset labels were not used during clustering, but only to evaluate the recovered assignments. Clustering performance was assessed using classification accuracy and confusion matrices comparing true and recovered vibrissal identities. To determine whether identity recovery exceeded chance levels, a permutation test was performed independently for each feature set. Vibrissal identity labels were randomly shuffled across axons 10,000 times, preserving the number of axons per vibrissa and the original spatial cluster assignments. For each permutation, optimal cluster-to-identity matching was repeated using the Hungarian algorithm, generating a null distribution of classification accuracies. Statistical significance was calculated as the proportion of permutations yielding an accuracy equal to or greater than the observed accuracy.

### Barrelette assignment to vibrissae

First, we used nuclei distributions in the brainstem to identify barrelettes. We plotted the density of nuclei in the coronal plane in 150 µm thick sliding windows which produced the classic honey-comb shapes of barrelettes, marked by cell dense walls with empty hollows. Next, we overlaid these data with ending profiles of afferents that we traced into the brainstem dataset. We then assigned barrelettes to vibrissae by visually matching the density center of afferents by vibrissa (Fig. 2) with a barrelette, by drawing polygons in the sliding windows. We extrapolated between the polygons along the rostro-caudal extent of PrV, which resulted in a vibrissa mask. All nuclei that were located within this mask were then assigned to the respective vibrissa.

### End-to-end conduction analysis

First, we spliced the annotations from our vibrissa-nerve-brain, follicle re-imaging and high-resolution brainstem data together. We used the coordinate system of the vibrissa-nerve-brain data as reference. Next, we applied a rigid transformation to the other two annotation coordinate systems using xyz coordinates of ∼20 landmarks per dataset-match as reference. This allowed us to splice the reconstructed axonal trajectories seamlessly. Because axonal visibility in the high-resolution brainstem and the follicle-reimaging data was both better than in the vibrissa-nerve-brainstem dataset, we discarded reconstruction overlap only from the vibrissa-nerve-brainstem reconstruction.

We estimated the diameter of lumen and thickness of myelin from segmentation data. Because our segmentation method used skeleton nodes as local segmentation-seeds, each annotation segment was a priori matched to a skeleton node id (see Methods section on automated segmentation). We then averaged the segmented area per z-slice (segmentation was done in the xy plane) of all skeleton node ids that were present in one internode segment and calculated the diameter by approximating the axon as a cylinder. We used the local angle of the axon trajectories to correct the diameter to avoid biasing oblique running axons. This method was used for the vibrissa-nerve-brainstem and high-resolution brainstem data, because axons ran straight along the z-axis of the volumes. In the follicle re-imaging data we directly used the segmentation masks to estimate the local diameter. Here, using the segmentation area per z-slice was not reliable, because axons curved. Again, we used axon skeletons to obtain the local trajectory of the segment and calculated diameters by approximating the axon as a cylinder.

Conduction velocity per internode segment was estimated according to Hursh ^41^ and Rushton ^42^. Accordingly, we computed velocity *v* from lumen diameter *d*, g-ratio *g* (lumen diameter/total fiber diameter) and and the constant *k* = 6, estimated for myelinated spinal axons:

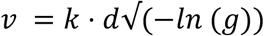

For axons of which we only had segmentation data in the brainstem (these shown in Extended Data Fig. 6; used to confirm club-like subtypes with larger n and across follicles), we omitted the correction term because for some axons node-to-node distance was not known due to incomplete tracing. From the internode segment velocity we calculate the estimated node-to-node conduction delay using the axonal path length. Absolute conduction delays from follicle terminal to brain (Schwann-oligo transition) was calculated by accumulating conduction delays across the entire axon. We did not use D1 axons for this analysis because the follicle was partially damaged and because we could not match traced axons from XPCT to XNH datasets.

### Z-score analysis of conduction changes at nerve landmarks

To test how axonal architecture changed relative to landmarks (follicle exit, peripheral to central branch transition and the ganglion branch carrying node and Schwann to oligodendrocyte transition), we calculated for each segment the deviation of internode length, lumen diameter or myelin thickness relative to the axon’s mean. Next, we plotted these z-scored values per axon (thin grey lines, Fig. 3d, 3f), whereby segments were zeroed to the relative landmark, for 10 node segments in either direction. In black, we overlayed these values with the mean across all axons. For the internode length z-score analysis at the Schwann to oligo transition, we omitted the first oligo (brain) internode segment length, because these initial Ranvier nodes were not yet covered by our high-resolution XNH datasets and we were not able to reliably annotate them from the lower-resolution XPCT datasets. These visibility issues were only present in the regions immediately following the Schwann-oligo transition, due to decreased signal-to-noise ratios imposed by the large diameter brain-piece, which casted a ‘shadow’ in XPCT imaging. The traceability of axon trajectories was not affected.

### Kernel density weighted average for axonal geometry features

We display the average of axonal geometry features continuously along the body-to-brain axis as a ‘smooth running average’. To this end, we used a kernel density weighted function to compute the average feature *θ_smoot_*_ℎ_ of local feature *θ* along position *z* with 250 µm smoothing *σ* according to the formula:

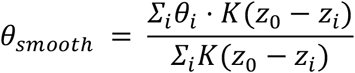

with

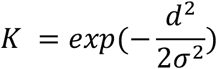

### Prediction of club-like end-to-end conduction velocities from brainstem data only

We only reconstructed the end-to-end axonal geometry in a subset of axons from C1, C2 and D2 axons in one sample (GM25_10). Yet we had axonal geometry data available in all high-resolution XNH brainstem datasets. Nerve conduction velocities correlated well with brainstem only data (Extended Data Fig. 6). To confirm whether club-like subtypes were also present in the other datasets, we used logistic regression trained on brainstem only data to predict nerve velocities of end-to-end reconstructed axons. Leave-one-out accuracy was 0.78. We used these predictions to then classify club likes into slow and fast subtypes, which we then used for assessing their brainstem targeting profiles in Fig. 5.

### Brainstem branch quantification

We reconstructed main-branches; that is branchlets which protruded from the main-axon into the PrV neuropil. These branches were manually annotated by human expert annotators. For ∼50% of all axons, branches were annotated twice and independently. In case of disagreement, branch events under question were separately visually inspected and only counted if both annotators came to agreement. For main-branch quantification per afferent type, we only considered axons with a minimum main-axon path-length of 900 µm inside the high-resolution XNH dataset to omit branching info of axons that were cut-off because they left to the sides of the imaging volumes.

For sub-branch quantification we considered all main branches that could be traced until myelination stopped (i.e. when they reached their putative target region in the PrV neuropil). In other words, all axons that were cut off because they left to the sides of the volumes or were lost due to visibility issues within the tract were excluded. We used a Kruskal Wallis test to compare sub-branch composition across afferent types.

### Brainstem type targeting

First, we normalized the XNH datasets by defining the first and last branchpoint per dataset along the rostro-caudal axis as 0 and 1 respectively. We plotted all brainstem targeting profiles on this per-dataset normalized grid. Next, we assessed ‘flatness’ by testing whether afferents were distributed non-uniformly along PrV depth. To this end, we computed a Gaussian-smoothed density of ending profiles and quantified the standard deviation of the density divided by its mean. We compared this to a null distribution, which we obtained by drawing the same number of endings uniformly across PrV depth 2000 times from where we computed the same statistic. P values refer to the fraction of null distributions that were at least as non-uniform as the one actually observed.

### Same type pairwise distance test

We quantified pairwise comparisons of targeting alternation considering only club and lanceolate endings. We also quantified pairwise comparison of follicle height difference and estimated conduction velocity across all available endings. Pairwise comparisons were done in 20 µm bins of PrV depth separation.

We assessed across-type brainstem targeting avoidance by asking for the probability to encounter the same type at given separation depths along PrV depth. We formed pairs of all branch endings (either club vs lanceolate or club vs rest) and calculated the probability to encounter either the same or the other type at these pairwise distances (that is the number of the same type/all pairs at this distance). Follicle height and conduction velocity were expressed as % of the dataset mean and the absolute difference between pairs is shown. Pairing was only allowed across axons and only within datasets.

To test for periodicity, we fitted y(d) = a + b·cos(2πd/P) + c·sin(2πd/P) to each curve by weighted least squares, with bins weighted by their number of pairs, for 200 candidate periods P between 150 and 600 µm, and used the maximum amplitude A = √(b² + c²) across periods as the test statistic. For velocity and follicle height, we additionally evaluated the amplitude at the best-fitting period of the type curve (378 µm). As a shape independent test, we calculated curve ‘flatness’ by computing the standard deviation around its own mean and compared this to the result of a shuffle (20,000 permutations), where features (type labels, follicle height, estimated conduction velocity) were shuffled among axons within each dataset, so that all endings of an axon kept one label. The curves significantly deviated from the shuffle curve with p = 0.03 for clubs vs lanceolate and p = 0.005 for club vs rest, p = 0.006 for velocity, p = 0.003 for follicle height.

## Extended data figures

**Extended Data Fig. 1.**
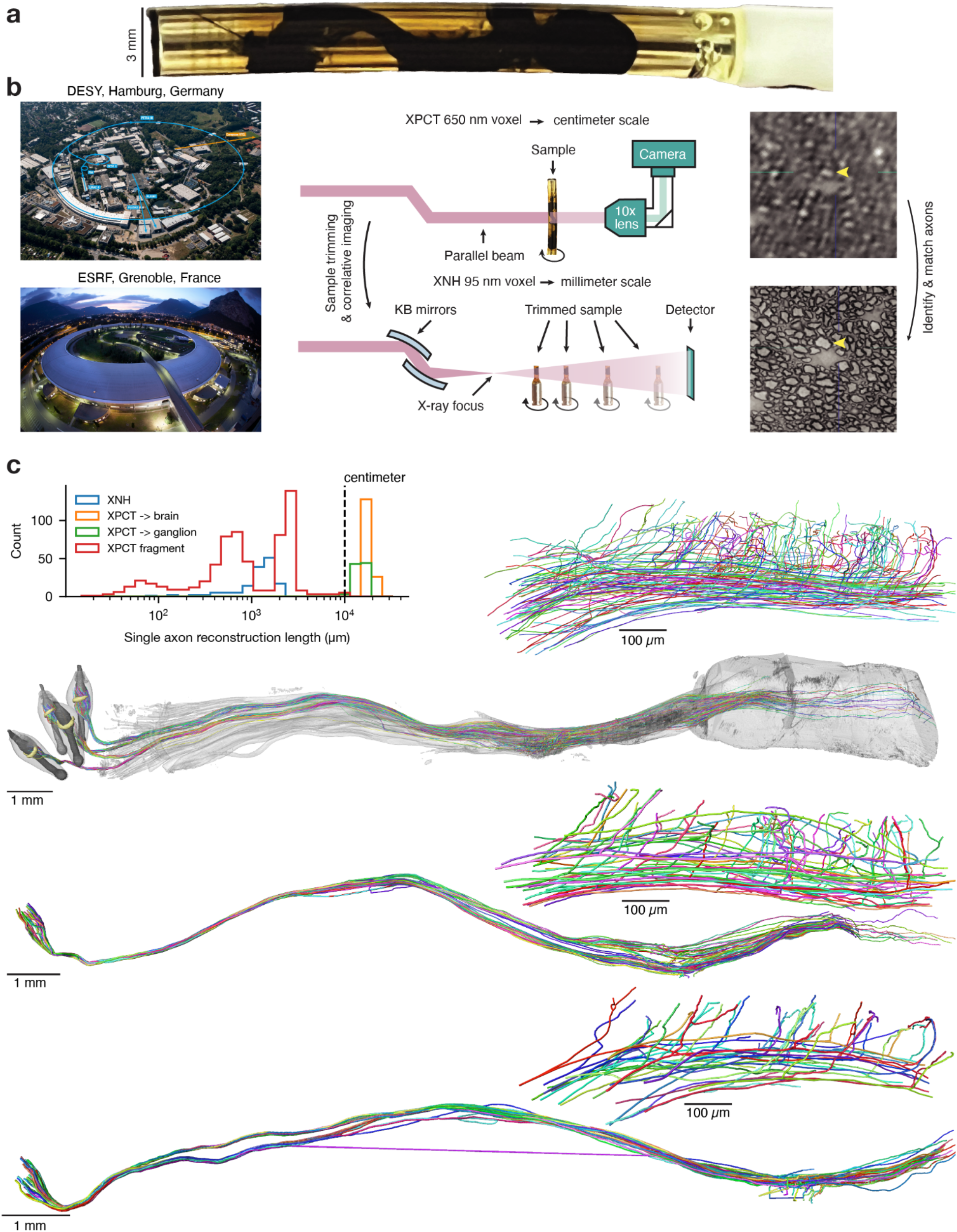
Multiscale imaging workflow and overview of reconstructed datasets. **a,** Photograph of an osmium stained and resin embedded vibrissa-nerve-brainstem sample. **b,** We first imaged entire vibrissa-nerve-brainstem samples with X-ray phase-contrast tomography (XPCT) at the GINIX setup of the P10 beam line at DESY (Hamburg, Germany) (photo taken from https://photon-science.desy.de/facilities/index_eng.html) at 650 nm voxel size. Next, we trimmed the samples to brainstem target regions, re-embedded them and imaged them with X-ray holographic nano-tomography (XNH) at the ID16A beam line of at ESRF (Grenoble, France) (photo taken from https://www.embl.org/news/science/grenoble-beamline-update/) with 95 nm or 100 nm voxel size. By aligning datasets in overlapping regions we could identify and match axons for seamless end-to-end reconstruction. Yellow arrowheads point toward the same axon in both XPCT (upper image) and in XNH data (lower image). **c,** In total we imaged three vibrissa-nerve-brainstem samples through multiscale X-ray imaging and reconstructed afferent innervation from body-to-brain, resulting in a total of >5 m axonal wiring. The histogram displays individual axon path lengths, color coded by their tracing-length category. 155 axons reached into the brainstem region with >1.6 cm tracing length and 245 reached into the ganglion region with >1.1 cm tracing length. Out of these axons we used subsets for analysis, depending on whether they were present in the overlapping field of views of XPCT and XNH data (required for brainstem analysis) or whether we were able to detect branches in the ganglion region (for ganglion analysis). Several other axons remained fragmented with variable tracing length. In one sample (GM25_10) we reconstructed C1, C2, D1 (partially) and D2 vibrissa follicle axons and also peripheral architecture. In two other samples (GM25_17 and GM24_200) we only reconstructed axons from the C2 vibrissa follicle.

**Extended Data Fig. 2.**
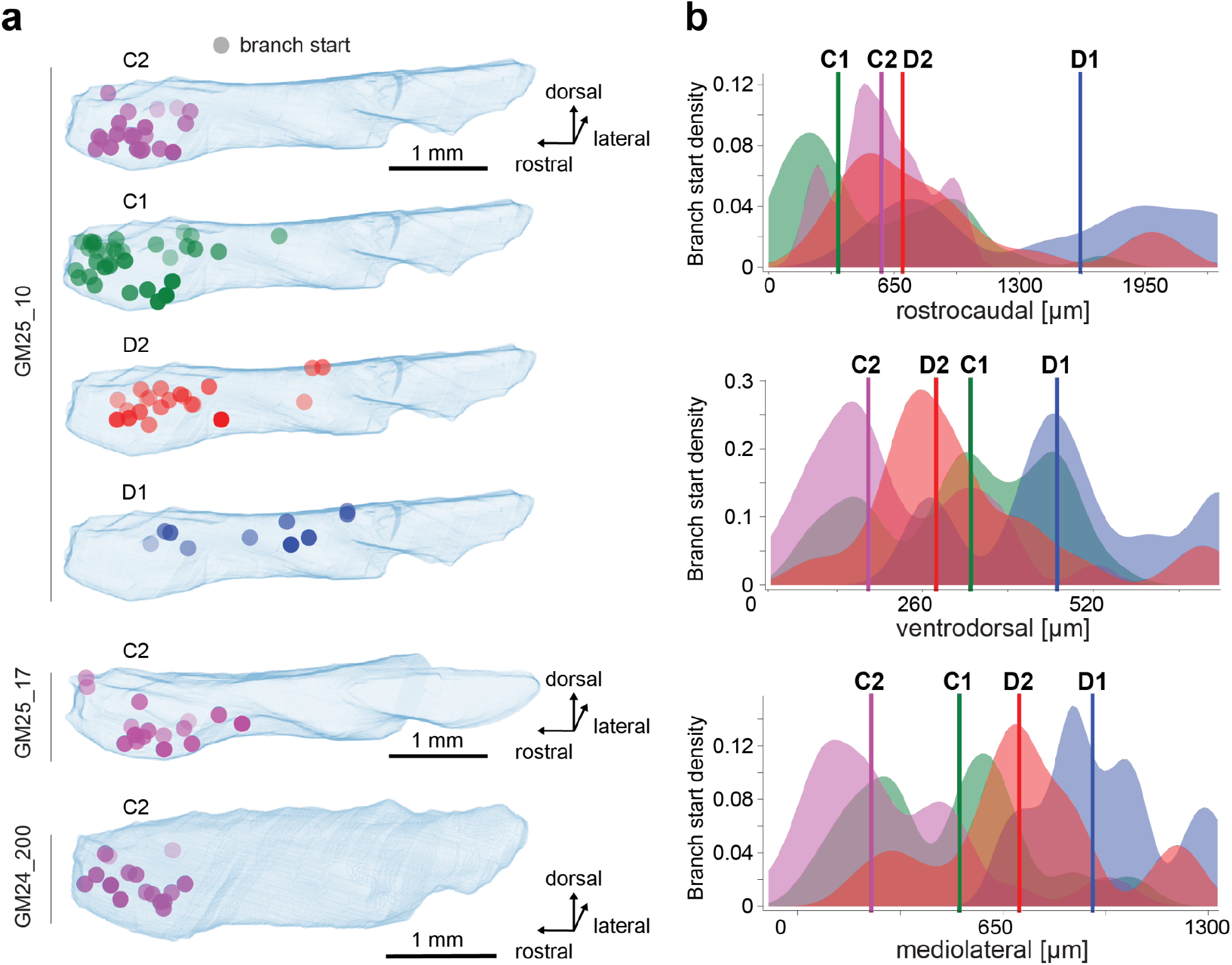
Follicle topography in the ganglion across datasets. **a,** Distribution of branch starts across follicles and datasets, each one framed in a common anatomical coordinate system (see methods). Notice the low variance, especially along the rostrocaudal, of the C2 branches across datasets compared to the within dataset across follicles. **b,** Branch start density in the GM25_10 ganglion across follicles and coordinates. Notice that while the ventrodorsal dimension yields mean branch position (colorcoded vertical lines) ordered by arcs, the mediolateral dimension does it by rows. Kruskal-Wallis for distribution difference between follicles: rostrocaudal (H=22.950, p<0.0001), ventrodorsal (H=26.628, p<0.0001) and mediolateral (H=26.720, p<0.0001). Gaussian kernel density estimates were computed using a bandwidth of 0.15 times the standard deviation of each group.

**Extended Data Fig. 3.**
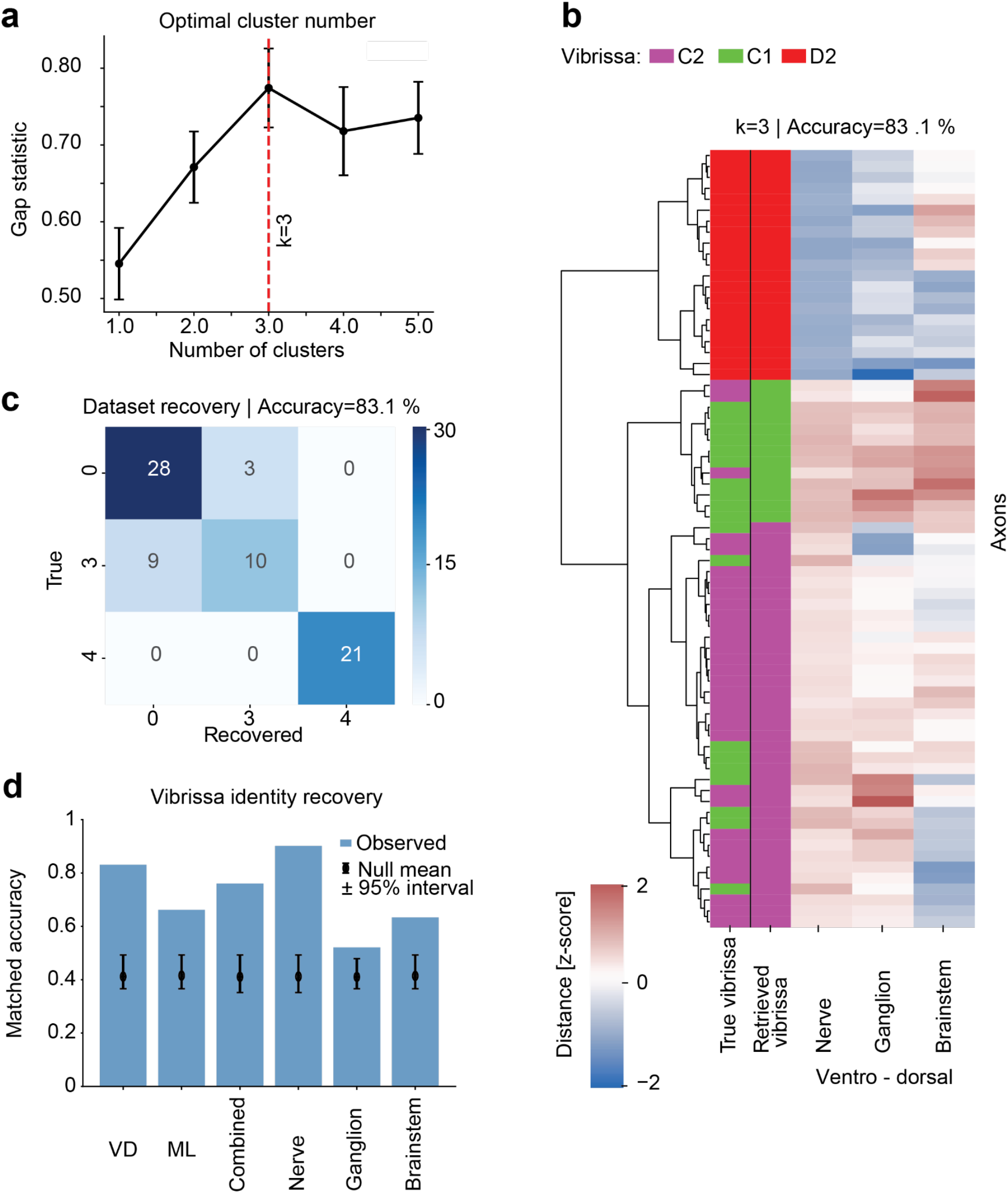
Vibrissae identity inferred from trigeminal spatial features. **a,** Gap statistic analysis to determine the optimal number of clusters based on the ventrodorsal positions of axons in the nerve, ganglion, and brainstem. The optimal number of clusters (k = 3) is indicated by the red dashed line. **b,** Hierarchical clustering of axons using Ward’s linkage method applied to three Z-scored spatial features representing their ventrodorsal positions in the nerve, ganglion, and brainstem. Left: Ward dendrogram showing the hierarchical relationships between axons. Right: True vibrissa identities, recovered dataset identities, and the three spatial features, ordered according to the dendrogram. Recovered identities were assigned by matching the three clusters to the original datasets. **c,** Confusion matrix comparing the true dataset identities with those recovered by hierarchical clustering (C2: 31, C1: 19, D2: 21). Rows represent true dataset identities, and columns represent recovered identities. **d,** Matched accuracy compared to a null distribution obtained by applying 10000 times the matching identity procedure to randomize identities. The same procedure was applied to different combinations of nerve mean trajectory, ganglion branch starts and brainstem branch end. VD = ventrodorsal. ML = mediolateral. For comparison, only axons with quantified branch ends in the brainstem were included. All p values < 0.001.

**Extended Data Fig. 4.**
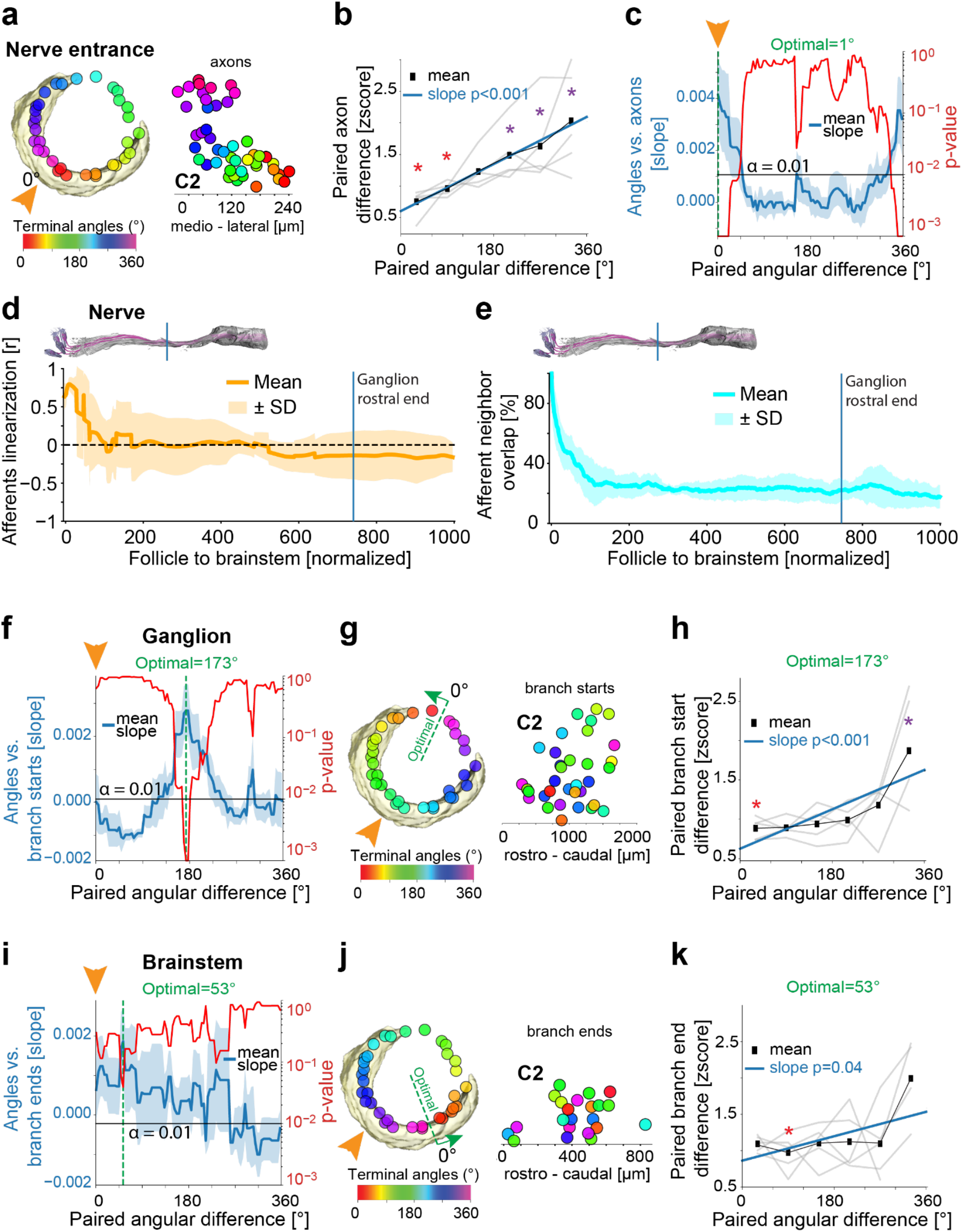
Transformation of the within-follicle organization along the trigeminal nerve. **a,** Left: Afferent terminals around a C2 vibrissa. Afferent angular position is color-coded, with 0° placed at the ringwulst center (orange arrow; Gerhardt et al., 2025). Right: Axon positions at the nerve entrance, color-coded by their terminal angles around the vibrissa. Y-axis is ventrodorsal. **b,** Pairwise axonal distance differences vs. pairwise terminal angle differences. Data from each follicle are shown in grey (two C2s from two samples, and C2, C1, and D2 from the same sample). Axon positions were z-scored to allow comparisons across follicles. Angles were binned in 60° intervals. The fitted line represents the global angle–distance relationship (blue; slope p-value indicated). Angle–distance relationships closer than expected by chance are indicated by orange asterisks, and those farther than expected by chance by violet asterisks. **c,** Best-fit slope of the angle–distance relationship across all possible angular rotations, starting at the ringwulst-centered zero (orange arrow). The optimal rotation (lowest p-value; green) coincides with the ringwulst-centered rotation. **d,** Linear regression between the angular positions of terminals in the follicle and the positions of their corresponding axons along the entire nerve. Mean Pearson’s r (orange). Individual follicles (grey). Ganglion rostral end (blue). Top: 3D rendering of the end-to-end afferents along the trigeminal nerve. Ganglion rostral end (blue). **e,** Percentage of the afferents’ neighbors in the follicle kept along the full extent of their path (100 % = 5 neighbors). **f,** As in c, but for pairwise branch start distance differences in the ganglion along the rostrocaudal axis. No significant optimal rotation was found along the other axes. **g,** Left: Afferent terminals around a C2 vibrissa. Afferent angular position is color-coded, with 0° placed at the optimal rotation found in the ganglion (green). Ringwulst center (orange arrow). Right: Branch start positions from a C2 vibrissa along the ganglions’ rostrocaudal axis, color-coded by their terminal angles around the vibrissa. Y-axis is mediolateral. **h,** As in b, but for terminal angles with the ganglion optimal rotation versus branch start positions in the ganglion. **i,** As in c, but for terminal angles with the new optimal rotation vs. branch end positions in the brainstem. First branches from multiple- and single-branch afferents are included. Second branches yielded no significant difference in the optimal rotation and are not shown. **j,** Left: Afferent terminals around a C2 vibrissa. Afferent angular position is color-coded, with 0° placed at the new optimal rotation (green). Ringwulst center (orange arrow). Right: Branch end positions from a C2 vibrissa along the brainstems’ rostrocaudal axis, color-coded by their terminal angles around the vibrissa. Y-axis is mediolateral. **k,** As in b, but for pairwise branch end distance differences in the brainstem.

**Extended Data Fig. 5.**
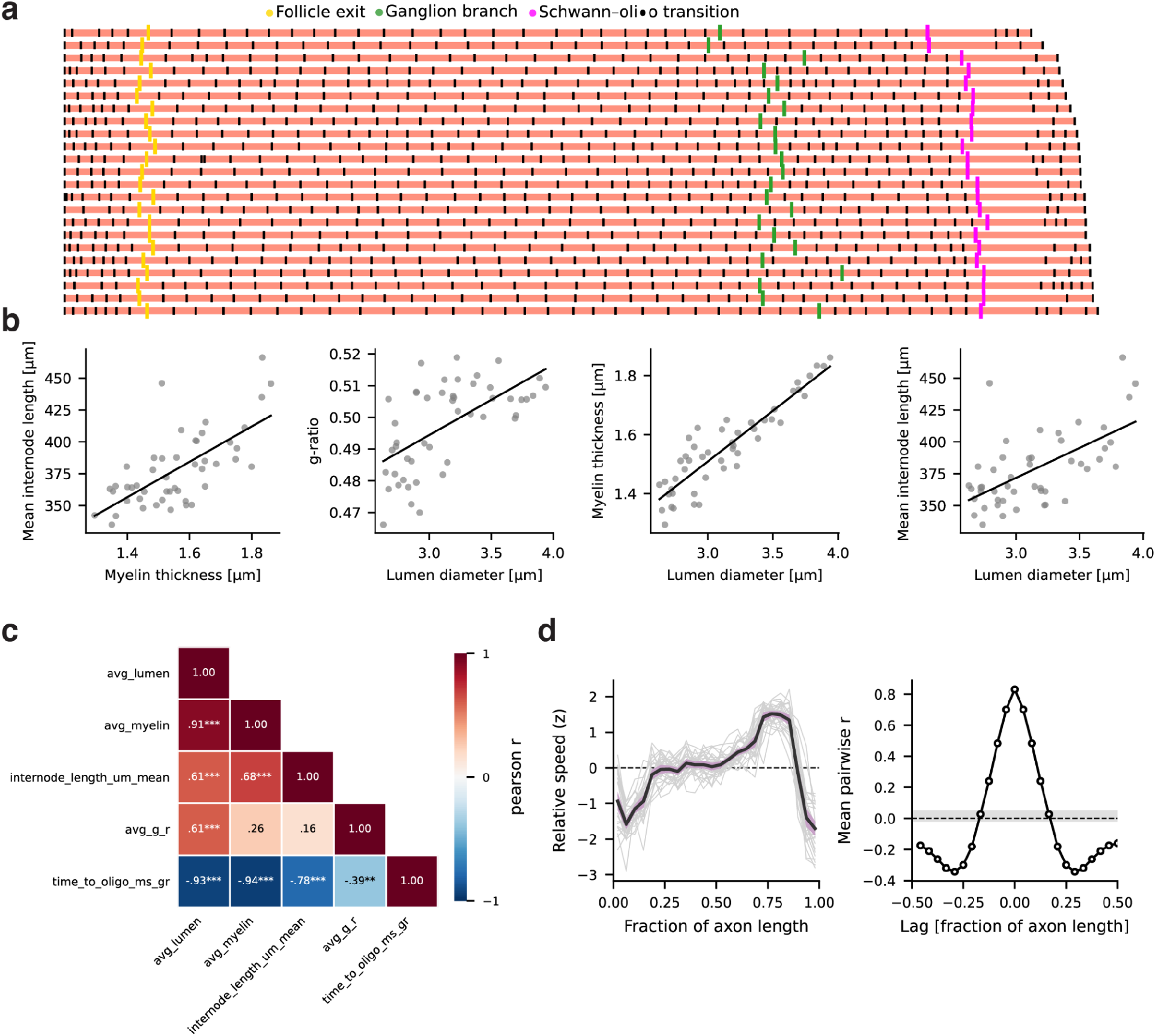
Properties of trigeminal vibrissa afferents underlying conduction. **a,** Schematics of axons with end-to-end reconstructed nodes of Ranvier. Landmark nodes are indicated. Note that the relatively long internode spacing between the Schwann-oligo transition node and the first brainstem node is likely due to poor visibility in this initial segment, where brainstem data was only available in XPCT data and did not yet overlap with XNH data. This only allowed us to trace the axon trajectory but not to reliably annotate the small myelin breaks which constitute nodes of Ranvier. **b,** Geometrical features that contribute to conduction velocities were correlated. Each dot shows the mean value per axon across the entire body-to-brain extent. Black line is a linear regression, see panel c for p and r values. **c,** Correlation matrix of all quantified conduction features. Color and numbers indicate pearson correlation coefficient r and stars indicate significance (* for p < 0.05, ** for p < 0.01, *** for p < 0.001). **d,** Left: Z-scored display of relative segment velocity per axon. Grey lines indicate individual axons and black line is the grand mean across all axons. Right: crosscorrelation of z-scored relative velocity. For each individual axon, we calculated the correlation coefficient r at given lags down or up the relative axon length.

**Extended Data Fig. 6.**
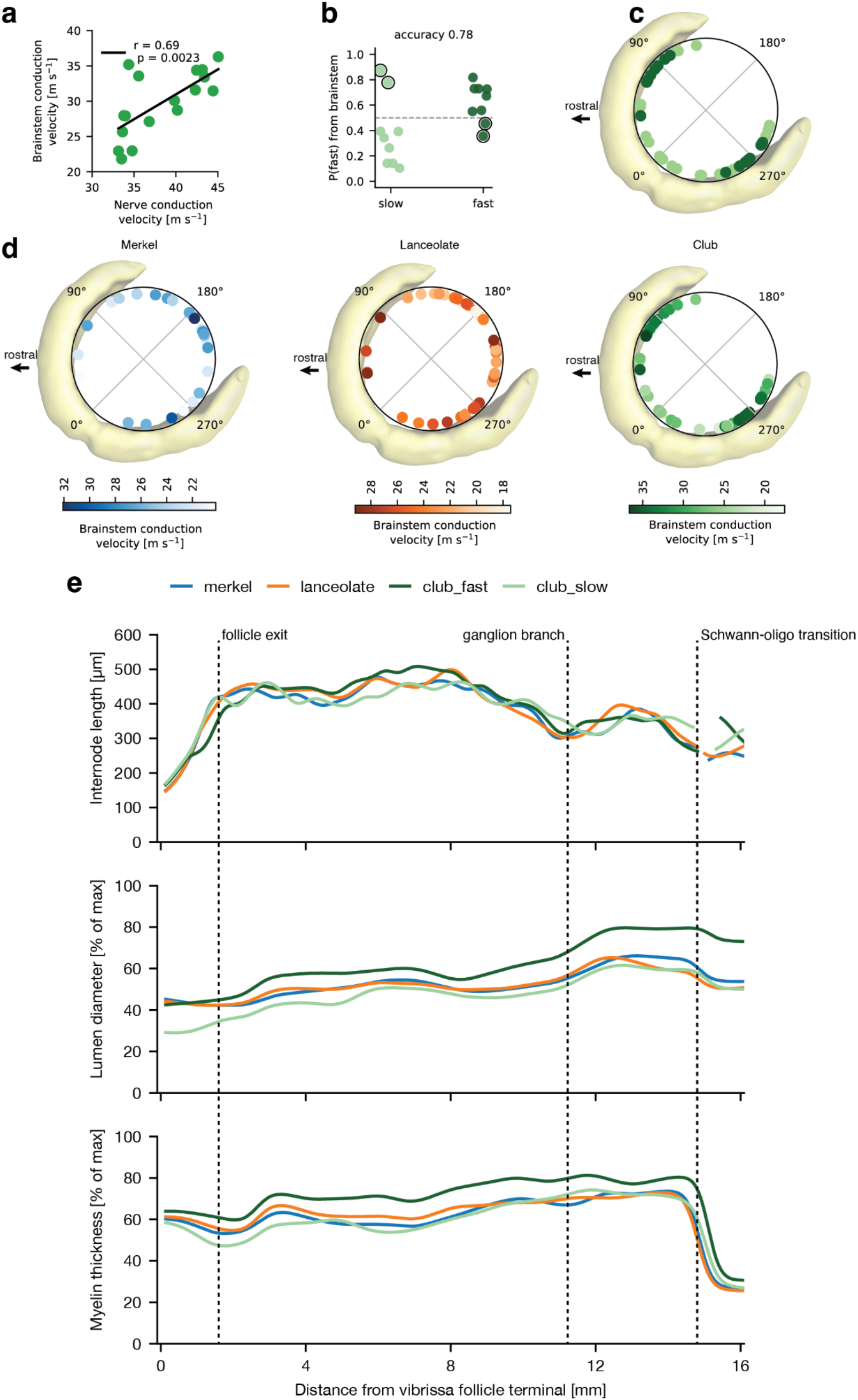
Brainstem-based axonal geometry recaptures end-to-end mechanoreceptor velocity predictions. **a,** Estimated conduction velocities of brainstem segments correlated with the average conduction velocity of the same axon along the entire nerve. **b,** Fast and slow club-like distinction which was based on velocity estimates quantified across the entire nerve could be recaptured with high-accuracy from their brainstem velocities. **c,** Predicted fast and slow club likes from brainstem data across all datasets terminated were also angularly polarized to the ends of the ringwulst. We did this, because we estimated conduction velocity in all brainstem datasets but only in one nerve dataset. **d,** Only club likes, but not Merkel and lanceolate afferents showed angular dependency on velocity. **e,** End-to-end quantification of axonal geometry parameters used for estimating conduction velocities. For each type the average along the trigeminal nerve is displayed based on a kernel density weighted function with 250 µm smoothing. Anatomical landmarks along the trigeminal nerve are indicated by dashed lines (follicle exit, ganglion branch, Schwann-oligo transition).

**Extended Data Fig. 7.**
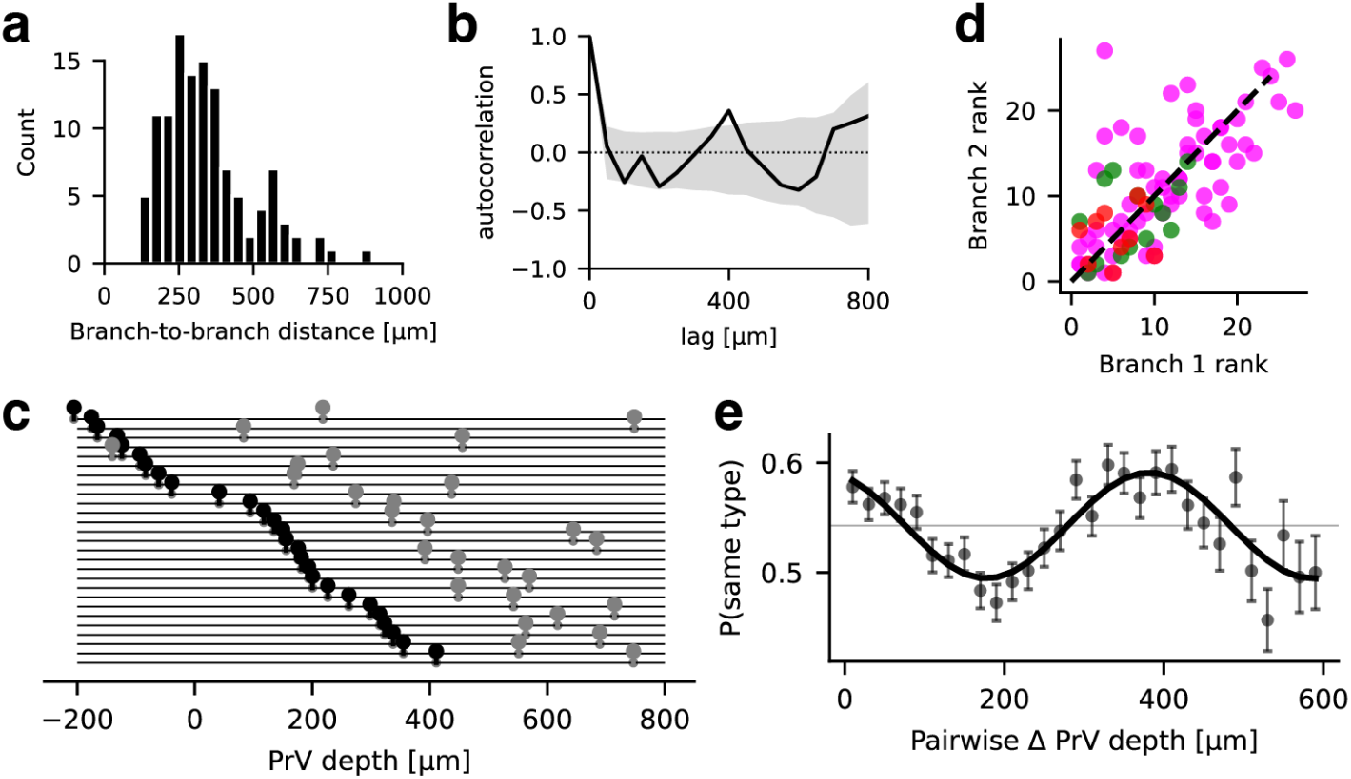
Afferents sequentially target PrV. **a,** Histogram of branch-to-branch distances per axon. **b,** Autocorrelation of branchpoint positions along PrV depth. Analysis was done per dataset and the black line shows the mean across all three datasets. Shaded grey area indicates shuffle distribution. **c,** Branchposition line diagram of C2 axons in the GM25_10 sample as an example. First branchpoints are shown in black and second branchpoints in grey. Axons were ordered from top to bottom by the rank of the first branchpoint. **d,** Rank of the first main branchpoint per axon, ranked among axons per dataset and per follicle, plotted against the rank of the second main branchpoint. Spearman rank correlation r = 0.69, p = 7.3 * 10^-11^. Magenta = C2, green = C1, red = D2. **e,** Probability to encounter the same afferent type (club type vs rest) at pairwise distances. Pairing was allowed only within datasets and across axons. Black line is a cosine fit, p = 0.001.

